# Large and Dense Networks Reduce the Performance of Multivariate Directed Functional Connectivity Estimates from EEG: A Simulation study

**DOI:** 10.64898/2026.12.04.771301

**Authors:** Katja Törmä, Jari Hyttinen, Narayan Puthanmadam Subramaniyam

## Abstract

Studying directed functional connectivity networks is essential for understanding brain function and pathology. However, estimating directed functional connectivity from electroencephalography (EEG) recordings remains challenging, and commonly used bivariate methods are prone to detecting spurious connections. Multivariate approaches have been proposed to address this issue and have shown good performance in large sparse networks, but their performance in large dense networks and under more realistic signal dynamics remains unclear. We evaluated the performance of generalized partial directed coherence (gPDC), multivariate transfer entropy (mTE), and PCMCI in large dense networks using multivariate vector autoregressive (MVAR) and extended Jansen-Rit neural mass model (NMM) simulations under varying signal-to-noise ratio (SNR) and sample-length conditions. MVAR simulations provided a validation benchmark, whereas NMM simulations enabled evaluation under more realistic EEG-like signal dynamics. All methods showed reduced performance with increasing network size and density. However, the magnitude of this decline depended on the simulation type. In MVAR simulations, the methods performed comparably, whereas in NMM simulations mTE was most strongly affected by increasing size and density, while gPDC and PCMCI showed similar overall performance. These findings indicate that signal dynamics can substantially influence the accuracy of directed connectivity estimates, especially in large dense networks.

## 2 Introduction

Reliable estimation of directed functional connectivity patterns from neural signals such as electroencephalography (EEG) remains a challenging problem in high-dimensional systems. To infer a directed functional network, bivariate directed functional connectivity methods can be used, however, bivariate methods estimate interactions between a pair of network nodes (Novelli and Lizier, 2021), which can result in detecting spurious links due to cascade or common driver effects (Wibral et al., 2014). To address this challenge, bivariate methods have been extended to a multivariate framework to reduce the number of spurious links by defining a minimal conditioning set (Novelli and Lizier, 2021). This is particularly relevant for epilepsy, where network density may change across seizure progression (Burns et al., 2014) and accurate connectivity estimation could support treatment assessment of drug-resistant epilepsy (DRE) patients.

Partial directed coherence (PDC) is a widely used multivariate Granger causality-based method that quantifies directional frequency-specific interactions between signals under linear vector auto-regressive (VAR) assumptions (Baccalá and Sameshima, 2001; Lagarde et al., 2022; Li et al., 2025). In contrast, directed model-free approaches, such as transfer entropy (TE) can detect both linear and nonlinear links between variables, since no assumptions are made on the underlying system (Novelli et al., 2019). Causal inference approaches such as PCMCI fall between these two categories, as the choice of the conditional independence test determines whether only linear links or both linear and nonlinear links can be detected (Runge, 2018).

Despite the insensitivity to the nature of links, the curse of dimensionality poses difficulties for the estimation of nonlinear multi-dimensional networks with multivariate TE (mTE) due to its computational complexity (Novelli et al., 2019). Specifically, inflation of the dimensionality of the probability distribution to be estimated (Runge et al., 2012) is a substantial bottleneck for estimating whole-brain connectivity, where the number of variables can reach hundreds in EEG recordings (Seeck et al., 2017). To address this, greedy conditioning approaches have been developed to make multivariate causal inference with TE feasible for high-dimensional network estimation, enabling the analysis of networks with even 100 nodes (Novelli et al., 2019). This has also been addressed by PCMCI, which enables the analysis of multivariate time series comprising up to 100 variables, even for limited sample sizes (Runge, 2018).

However, high dimensionality of the estimation problem is only partially a result of the size of the network. Also, high density of connections tends to increase the cardinality of the conditioning set however, previous simulation studies have opted for sparser networks (Novelli et al., 2019; Runge et al., 2019; Arab et al., 2025). While these studies have shown that PCMCI and mTE are able to estimate reliably the connectivity structure in large and sparse networks (Novelli et al., 2019; Runge et al., 2019), it remains unclear how these methods perform when the density of connections is increased. Notably, in neurological diseases such as epilepsy, the density of connections may vary between states during seizure progression (Burns et al., 2014), and therefore validation only on sparse networks is insufficient.

Validation studies commonly rely on multivariate VAR-models (MVAR) (Novelli et al., 2019) or linear and nonlinear simulated time series which do not describe any specific natural phenomena (Novelli et al., 2019; Runge et al., 2019). They provide a useful reference framework for benchmarking methods but may not sufficiently reflect realistic EEG dynamics. However, as described in Runge (2018), to evaluate the performance of causal inference methods, the validation model should be realistic in terms of domain-specific properties. Therefore, EEG signals, which are known to have specific signal characteristics such as non-stationary, nonlinear dynamics, should be simulated with a model that allows modeling such characteristics. One such option is neural mass models (NMM) such as extended Jansen-Rit NMM, which describes the brain dynamics with ordinary differential equations and can generate EEG-like signal dynamics for denser and larger directed networks (Zavaglia et al., 2010).

Despite the nonlinear nature of the extended Jansen-Rit NMM, change in NMM parameter values can change the working regime of the model from quite linear to nonlinear region and affect the connectivity estimates (Ursino et al., 2020). Particularly, bivariate TE (bTE) values have been observed change linearly as a function of the coupling strength (Ursino et al., 2020). Whether a similar relationship between multivariate functional connectivity estimates and coupling strength exists in large and dense networks is currently unknown.

Performance of these methods is influenced not only by the network properties and signal type but also by the quantity and quality of the measured signals. Higher signal-to-noise ratio (SNR) has been shown to improve the performance of both gPDC and mTE (Wang et al., 2014; Karimi and Shamsollahi, 2022), while the performance of PCMCI under varying SNRs is unknown. In addition, gPDC, mTE, PCMCI generally benefit from longer signal lengths (Wang et al., 2014; Novelli et al., 2019; Runge et al., 2019). However, it remains to be investigated, whether these methods scale well with increased dimensionality via higher density, under varying SNR and signal length conditions. This becomes particularly relevant with neural signals such as EEG, where the length of the signals may be limited and SNR can be low (Luck, 2014).

In this paper, the aim is to evaluate the performance of three directed functional connectivity methods, comparing the widely used model-based approach gPDC with the more recently developed multivariate methods mTE and PCMCI. First, we investigate how NMM parameters affect connectivity reconstruction in a 3-node network. Second, we examine the effects of network size (20–60 nodes), density (5–20 %), coupling strength, SNR and sample size on performance in large-scale NMM simulations. Finally, we compare these results with MVAR simulations to assess how conclusions depend on the underlying signal model.

## 3 Methodology

### 3.1 Functional connectivity methods

#### 3.1.1 Partial Directed Coherence

Partial Directed Coherence (PDC) is a multivariate directed spectral functional connectivity method, introduced by Baccalá and Sameshima (2001). Motivated by the need to understand functional connectivity in terms of neural oscillations, PDC extends the framework of coupling introduced by Granger (1969) from pairwise coupling measure to multivariate approach in the frequency domain (Baccalá et al., 2007). Referred to as Granger causality, this framework states that if the prediction of a time series can be improved by incorporating the past values of another time series, beyond the information contained in its own past values, then the latter time series is said to Granger-cause the former (Granger, 1969).

Although PDC was originally derived through a multivariate VAR model, the core of PDC rests on spectral factorization and thus other measures than VAR modeling can be applied to obtain PDC estimates (Baccalá and Sameshima, 2022). However, VAR model remains a convenient tool for spectral factorization and it is defined as

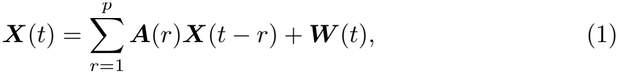

where ***A***(*r*) are the coefficient matrices for model order *r* and ***W*** (*t*) is the innovation process, i.e. white uncorrelated zero mean input process at a time step *t* (Baccalá et al., 2007; Baccalá and Sameshima, 2022). Through Fourier transform the spectral representation of this equation can be obtained:

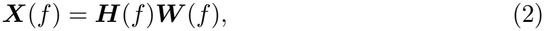

where 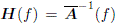 is the transfer matrix of the system for frequency *f*. The elements of 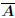 for 1 ≤ *i, j* ≤ *N*, where *N* is the number of variables, are

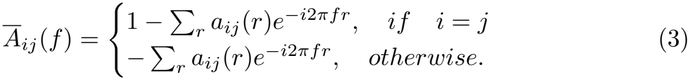

For ordinary coherence cross-spectral power density matrix ***S***(*f*) is required, however to obtain directional information of the coupling, spectral factorization is applied by using Eq.(2):

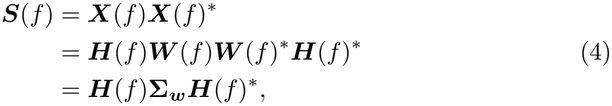

where *^∗^* denotes Hermitian matrix and **Σ*_w_*** is the covariance matrix of the innovation noise ***W*** (*n*). Therefore, values of ***H***(*f*) and **Σ*_w_*** can be used to compute measures such as directed transfer function (DTF) or directed coherence (Baccalá and Sameshima, 2001). However, ***H***(*f*) is implicitly dependent on the elements of left over time series variables when analyzing more than two time series (Baccalá and Sameshima, 2021). Therefore, to obtain a directed coupling measure that estimates Granger causality in frequency domain purely based on the elements of ***A̅***(*f*), PDC was formulated:

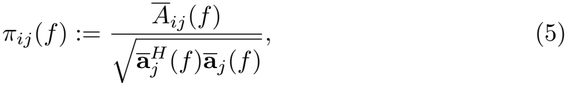

where **a̅***_j_* is the *j*-th column of **A̅**(*f*) (Baccalá and Sameshima, 2001). By rejecting the null hypothesis for PDC, i.e.,

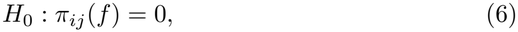

directed influence from *X_j_* to *X_i_* is implied (Baccalá et al., 2007). However, PDC is not scale invariant, which may lead *π_ij_* to approach zero, even in the presence of a link between the variables (Baccalá et al., 2007). Therefore, the null hypothesis cannot be rejected, and this can cause inflation in false negatives detected (Baccalá et al., 2007). To avoid this, PDC has been modified to generalized PDC (gPDC):

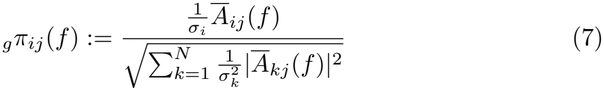

where *σ_i_* and *σ_k_* are the standard deviations of the innovation processes *w_i_*(*n*) and *w_k_*(*n*) (Baccalá et al., 2007). In this work, we have evaluated gPDC by utilizing a Python library PyPDC. The significant links were determined by testing the gPDC values against a surrogate distribution, which was obtained by phase shuffling the original time series. The number of surrogates used for each condition was 1,000 as running the analysis with 10,000 surrogates did not provide much of an improvement.

#### 3.1.2 PCMCI

PCMCI is a causal discovery method based on graph theory, first introduced by Runge (2018). In this framework, graphs are employed to describe the structure of a causal model and to introduce a stochastic relation between the graph nodes and their parents, thus allowing the quantification of statistical interdependencies between the nodes (Ay and Polani, 2008). This method incorporates two main steps: 1) a condition selection step with PC_1_-algorithm, which is based on PC-stable algorithm (a Markov discovery algorithm named after its inventor Peter and Clark) and 2) Momentary Conditional Independence test (MCI), thus giving the method its name.

In the first step, PC_1_-step, relevant conditions, i.e. the relevant parent variables for each variable, are identified, since according to causal Markov property it is sufficient to condition only on the parents of a variable *X^j^*(*t*) to avoid spurious link detection. Thus, the purpose is to limit the computational load in the next step by removing the variables that would be most unlikely to contribute to the variable in question. PC_1_-algorithm iterates through all variables *X^j^*(*t*) ∈ ***X***(*t*) belonging in the network. The step begins with a fully connected graph, i.e. the intial set of parent variables includes all parent variables: *P*^^^(*X^j^*(*t*)) = (***X***(*t* − 1)*, **X***(*t* − 2)*, …, **X***(*t* − *τ_max_*)). The null hypothesis to test the significance of each link is:

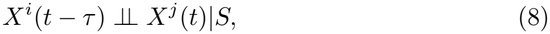

where *S* are *p* strongest parents in *P*^^^(*X^j^*(*t*)) \ {*X^i^*(*t* − *τ*)}. For *p* = 0 the null hypothesis is just unconditional independence:

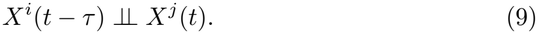

If the null hypothesis cannot be rejected, the link is removed.(Runge et al., 2019)

However, after PC_1_-step, the estimated set of parents may include false positives and therefore, once an estimate *P*^^^(*X^j^*(*t*)) of the parent set is obtained, MCI-step is performed to determine the final significant links in the network by conditioning with the variables from *P*^^^(*X^j^*(*t*)). The null hypothesis for MCI-step is:

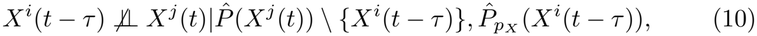

where *P*^^^*_pX_*(*X^i^*(*t* − *τ*)) ⊆ *P*^^^(*X^i^*(*t* − *τ*)) is the set of *X^i^*(*t*−*τ*) parent variables with *p_X_* strongest links. Thus, the MCI-step is testing for a link *X^i^*(*t* − *τ*) → *X^j^*(*t*), while removing from the conditioning set variable *X^i^*(*t* − *τ*) and its strongest parents. If the null hypothesis is rejected, the link is removed.(Runge et al., 2019)

Several conditional independence tests can be used to test the null hypotheses in Eqs. (8) and (10). The Python package Tigramite offers several of these, including Partial Correlation (ParCorr), Gaussian Process Distance Correlation (GPDC) and Conditional Mutual Information (CMI). Due to different theoretical backgrounds, the conditional independence tests may have assumptions that affect the estimation. ParCor assumes linear behavior, whereas GPDC and CMI are more robust estimating nonlinear dynamics. In our study, we have applied ParCor for both MVAR– and NMM-simulations due to the computational speed it offers.(Runge et al., 2019)

Running PCMCI demands defining several parameters: *τ_max_*, *τ_min_*, *pc_α_* and *α_level_*. *τ_max_* and *τ_min_* are the parameters to define the maximum and minimum lag at which the connectivity is studied, respectively. *pc_α_* is the regularization parameter at the PC_1_-stage and *α_level_* is the significance level at which the matrix containing the p-values is thresholded. For this particular study, we chose *τ_max_*= 5, *τ_min_*= 1 based on the chosen lag in neural mass model simulations (interaction defined at time delay of 30 ms, while signals were downsampled to 100 Hz) and *pc_α_* was based on Akaike-criteria (AIC) as described in Runge et al., 2019. To set the *α_level_*, we chose 0.05 as this was set as the significance threshold for the other two methods.

#### 3.1.3 Transfer Entropy

Multivariate transfer entropy is an information theoretic measure, used to study directed functional connectivity in time series. Introduced by Schreiber (2000) the method relies on the concept of uncertainty and focuses on quantifying information transfer (Borst and Theunissen, 1999; Schreiber, 2000; Ay and Polani, 2008). In this paper, the aim was to address the lack of knowledge regarding the direction of information flow with another popular information theoretic method, mutual information. In this formulation the concept of generalized Markov property is used:

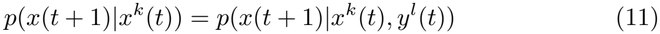

i.e. the current value in time series is only dependent on its previous value. In Eq.(11) *k,l* refer to *k* and *l* previous states of the variables up to and including time point *n*. This means that, if there is no information flow from state Y to state X, state Y has no influence on the transition probabilities on system X. Now transfer entropy is formulated as:

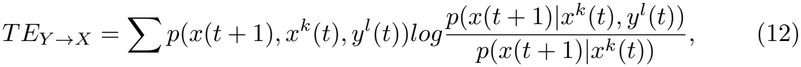

and if the generalized Markov property holds true for the studied system, transfer entropy is zero and no connectivity is discovered between the states. Otherwise, the opposite holds. Therefore, TE is a measure that quantifies the deviation from generalized Markov property.

However, in practice, instead of using Eq.(12), TE can equivalently be determined by computing conditional mutual information (CMI) (Ay and Polani, 2008), i.e.,

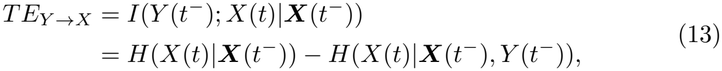

where *I(Y,X)* now denotes conditional mutual information and *H(X)* stands for entropy. Now, this can be extended to a multivariate form, where more than one source is considered:

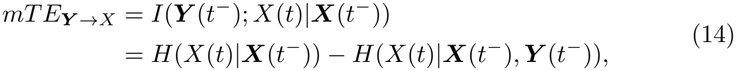

where ***Y*** (*t^−^*) are the past values of source variables.

The formulation in Eq.(14) has also been utilized in the IDTxl-package which offers a computational tool for estimating mTE (Wollstadt et al., 2019). This package offers several different estimators for estimating CMI. For signals simulated with neural mass model, we utilized the Kraskow-Stögbauer-Grassberger-estimator, i.e. KSG-estimator. However, since transfer entropy and Granger causality are equivalent for Gaussian variables (Barnett et al., 2009; Barnett and Bossomaier, 2012), for the simulated MVAR-signals we utilized Gaussian estimator.

### 3.2 Study design – chain network

To simulate neural activity in small networks with extended Jansen-Rit NMM (Zavaglia et al., 2010), we chose a 3-node chain topology, where three interconnected regions of interest (ROI) are connected via excitatory connections (Figure 1). To examine the effect of NMM parameter values on the performance of functional connectivity methods gPDC, mTE and PCMCI, we varied three parameters: coupling strength, input mean value and variance of input noise in the region of interest (ROI) 1. For all NMM parameter values we simulated the signals with sampling frequency of *f_s_* = 10000 Hz and then downsampled the signals to *f_s_* = 100 Hz, while the time delay between ROIs was 30 ms. The analyses were performed for signal lengths of 1,000, 5,000 and 10,000 samples and linear signal-to-noise ratios (SNR) of 1, 3, 5 as well as for signals without any added white noise. For each condition, 20 trials were run.

**Figure 1:**
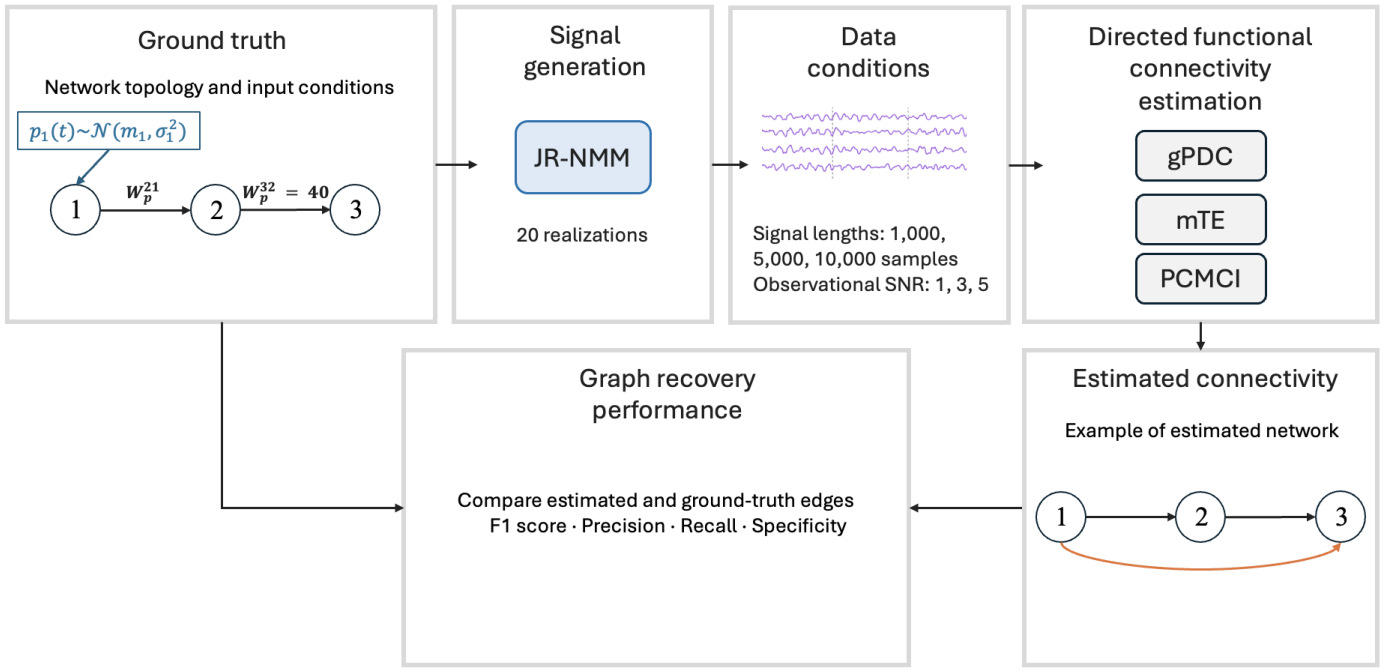
The pipeline for three node network. The strength of the link between nodes 2 and 3 was set to *W*_*p*_^32^ = 40, while the coupling strength *W*_*p*_^21^ between nodes 1 and 2 was varied. In addition, for node 1 the mean value *m*_1_ and the standard deviation *σ*_1_ of the input noise for extended Jansen-Rit NMM (JR-NMM) were varied. Directed functional connectivity was estimated with three multivariate methods, generalized partial directed coherence (gPDC), multivariate transfer entropy (mTE) and PCMCI. The analysis was performed for three signal lengths, 1,000, 5,000 and 10,000 samples and three linear signal-to-noise ratios (SNR), 1, 3 and 5. The networks estimated with these methods were compared with the ground truth and true positives (TP, black arrows), false positives (FP, orange arrow) and false negatives (FN) were used to obtain a measure of performance (*F*_1_, specificity, precision, recall).

#### 3.2.1 Coupling strength

The coupling strength *W*_*p*_^32^ between ROI 2 and ROI 3 was set to a constant value of 40, while the coupling strength *W*_*p*_^21^ between ROI 1 and ROI 2 was varied as *W*_*p*_^21^ = [10, 20, 30, 40, 50, 60, 70, 80]. The input mean value for ROI 1 was *m*_1_ = 0 and *m*_2_ = *m*_3_ = 0 for ROI 2 and ROI 3. The variance of input noise was defined as *σ*_1_^2^ = 9*/dt*, where *dt* is the integration step, for all ROIs.

#### 3.2.2 Input mean value

To evaluate the effect of input mean value to ROI 1, we defined coupling strengths *W* ^21^ *_p_*= *W* ^32^ *_p_* = 40 and varied the input mean value to ROI 1 as *m*_1_ = [0, 25, 50, 75, 100, 125, 150, 175, 200], while the input mean value for ROI 2 and ROI 3 remained as *m*_2_ = *m*_3_ = 0 and the variance of the input noise was *σ*_1_^2^ = *σ*_2_^2^ = *σ*_3_^2^ = 9*/dt*.

#### 3.2.3 Variance of the input noise

To evaluate the effect of variance of the input noise, we defined coupling strengths 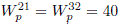 and varied the value of the variance of the input noise to ROI 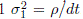, where *ρ* = [9, 25, 50, 75, 100, 125, 150]. For ROI 2 and ROI 3, the variance of the input noise was 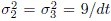 and the input mean value for all ROIs was *m*_1_ = *m*_2_ = *m*_3_ = 0.

### 3.3 Study design – large networks

#### 3.3.1 NMM-simulations

To study the performance of directed functional connectivity methods in larger networks with varying density and coupling strength, we simulated background EEG with extended Jansen-Rit NMM (Zavaglia et al., 2010). The parameters used in the model are shown in Table 3.3.2. In addition, the mean value of the input noise was *m_j_*= 0 and variance 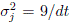. The time delay between ROIs was the same, 30 ms. To study the effect of the density of connections, the number of links in the networks was varied as 5 %, 10 % and 20 % of fully connected network. For instance, density of 5 % for 20 node network included 20 links and density of 10 % 40 links. We estimated the connectivity by using three multivariate directed functional connectivity methods, gPDC, mTE and PCMCI. We used each method to estimate the signals with lengths of 1,000, 5,000 and 10,000 samples and linear signal-to-noise (SNR) ratio of 1, 3 and 5, with white noise. This analysis was repeated for two ranges of coupling strengths, the weaker connections being randomly chosen from range 25-45 and the stronger connections from range 55-70. However, mTE was not estimated at 20 % density for 40 and 60 node networks as we observed a strong decline in performance already at 20 nodes.

**Figure 2:**
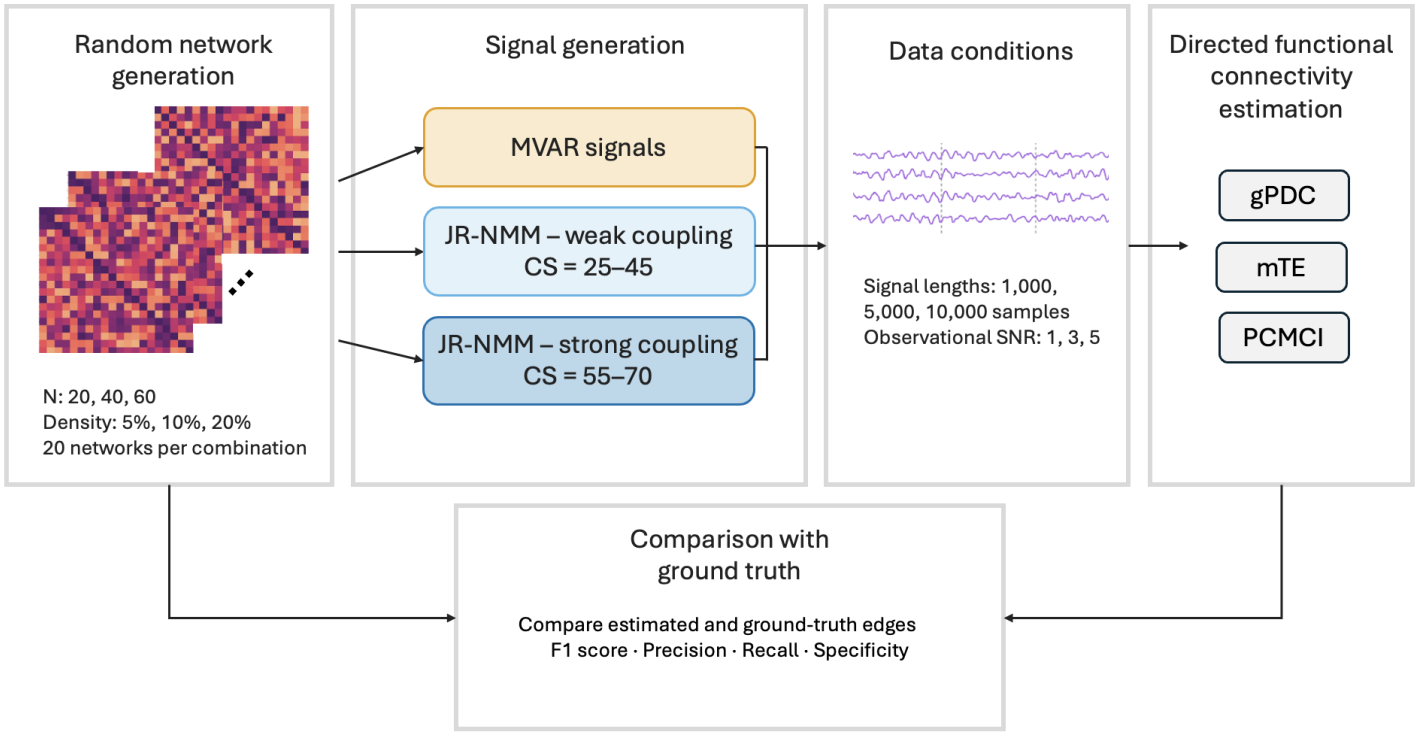
Pipeline for large networks. Ground truth is defined for networks of sizes 20, 40 and 60 nodes and densities of 5%, 10% and 20% of fully connected network. Three sets of signals are simulated based on the ground truth connectivity matrices, first using multivariate vector autoregressive (MVAR) model and second, extended Jansen-Rit neural mass model (JR-NMM) for two different coupling strengths (CS). The CS for each connection is randomly chosen from a range 25-45 for weaker coupling and 55-70 for stronger coupling. Directed functional connectivity is estimated with three multivariate methods, generalized partial directed coherence (gPDC), multivariate transfer entropy (mTE) and PCMCI. The analysis is performed for three signal lengths, 1,000, 5,000 and 10,000 samples and three linear signal-to-noise ratios (SNR), 1, 3 and 5. Estimation accuracy of these methods is evaluated with F1-score, precision, specificity and recall by calculating the number of true positives (TP), false positives (FP) and false negatives (FN).

#### 3.3.2 extended Jansen-Rit model

Extended Jansen-Rit model is a phenomenological model based on a system of nonlinear ordinary differential equations (Zavaglia et al., 2010), which describe a system consisting of neural masses i.e. populations involving components which behave as pyramidal neurons, and excitatory and inhibitory interneurons (Wendling et al., 2000). The model includes parameters such as intra-region synaptic constants *C_ij_*, synaptic time constants *ω_i_* and synaptic gains *G_i_*, which were assigned values shown in Table 3.3.2. Connectivity between populations can be simulated with excitatory and inhibitory input quantities 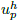 and 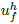, respectively. However, in this paper we only study excitatory influence between populations. The input quantity 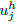 is written as

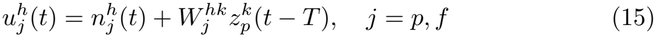

where *n_j_*(*t*) is Gaussian white noise. The weight factor 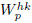 describes the strength at which the presynaptic region *k* interacts with postsynaptic region *h*. The equations of a single region of interest (ROI) are written as:

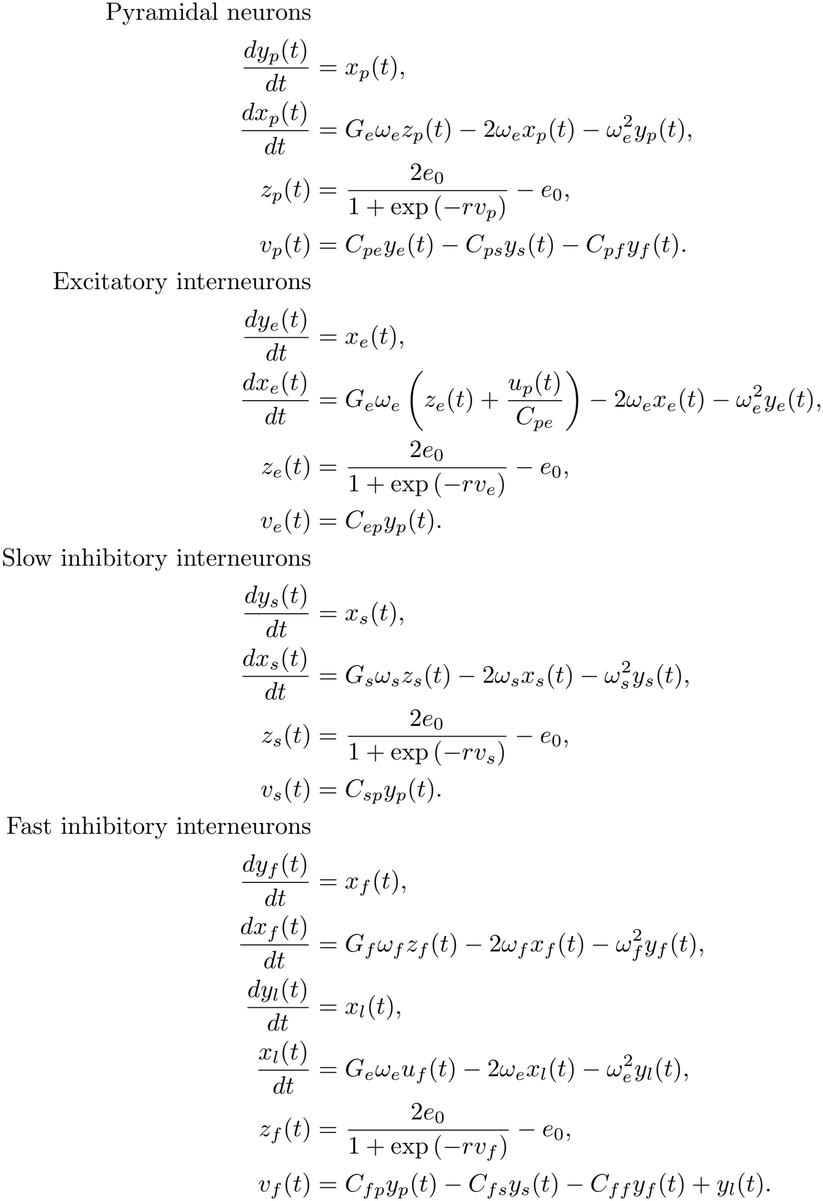

**Table 1:** Parameter values used to simulate background EEG signals with the extended Jansen-Rit model.

| **extended Jansen-Rit model parameters** |  |
|---|---|
| **Connectivity constants** |  |
| *C<sub>ep</sub>* | 40 |
| *C<sub>pe</sub>* | 40 |
| *C<sub>sp</sub>* | 40 |
| *C<sub>ps</sub>* | 50 |
| *C<sub>fs</sub>* | 20 |
| *C<sub>fp</sub>* | 40 |
| *C<sub>pf</sub>* | 60 |
| *C<sub>ff</sub>* | 20 |
| **Reciprocal of synaptic time constants** |  |
| *ω<sub>e</sub>* | 75 *s*<sup>−1</sup> |
| *ω<sub>s</sub>* | 30 *s*<sup>−1</sup> |
| *ω<sub>f</sub>* | 300 *s*<sup>−1</sup> |
| **Synaptic gains** |  |
| *G<sub>e</sub>* | 5.17 *mV* |
| *G<sub>s</sub>* | 4.45 *mV* |
| *G<sub>f</sub>* | 57.1 *mV* |
| **Saturation value of the sigmoid** |  |
| *e*<sub>0</sub> | 2.5 *s*<sup>−1</sup> |
| **Slope of the sigmoid** |  |
| *r* | 0.56 *mV*<sup>−1</sup> |

#### 3.3.3 Multivariate vector autoregressive signals

Multivariate vector autoregressive (MVAR) process is a simple linear *p*-order model of form:

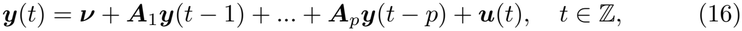

where ***y***(*t*) = (*y*_1_(*t*)*, …, y_K_*(*t*))*^′^* is a (*K* × 1) random vector, the *A_i_* are fixed (*K* × *K*) coefficient matrices, ***ν*** = (*ν*_1_*, …, ν_K_*)*^′^* is a fixed (*K* × 1) vector of intercept terms allowing for the possibility of a nonzero mean *E*(***y****_t_*), ***u****_t_* = (*u*_1_(*t*)*, …, u_K_*(*t*))*^′^* is a K-dimensional white noise or innovation process, which means that 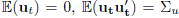 and 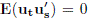 for *s* ≠ *t* (Lütkepohl, 2007). To ensure stability, the MVAR coefficients were chosen such that the spectral radius of the corresponding companion matrix satisfied *ρ*(***A***) *<* 1. For the VAR(1) model used here, this reduces to *ρ*(***A***_1_) *<* 1.

### 3.4 Performance estimation

To quantify the performance of these methods and make them comparable, we determined the *F*_1_-value of each analysis. Now, the *F*_1_-value is defined as follows:

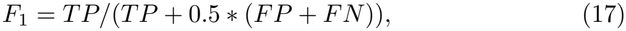

where, TP stands for true positive, FP for false positive, TN for true negative and FN for false negative. Other evaluation metrics used in this study were

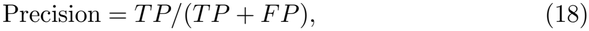

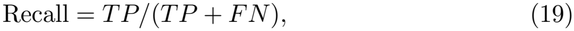

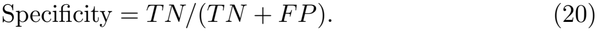

For gPDC, the computation of the *F*_1_-value is straightforward, the links obtained are compared with the ground truth connectivity structure. However, for mTE and PCMCI, this has to be done slightly differently, since both methods produce connectivity analysis for different time lags. In addition, PCMCI also produces estimated connectivity for contemporaneous links. Therefore, we evaluated the *F*_1_-value from connectivity matrix combined from each lagged matrix as OR-operator, excluding the contemporary lag in the case of PCMCI. We set the significance level for the links detection to be 5 % for all methods.

## 4 Results

### 4.1 Chain-network

#### 4.1.1 Coupling strength and sample size affect performance across methods and SNRs

The effects of coupling strength and sample size on *F*_1_ performance differed across methods, particularly at low SNR for 3-node chain NMM simulations (Figure 3). Increasing coupling strength generally improved *F*_1_ performance, with mTE showing the strongest dependence, particularly at SNR 1 as sample size is increased. For mTE, at SNR 1 and 5,000 samples, median *F*_1_-value increased from approximately 0 to 1 across the coupling strengths from 20 to 70. In contrast, gPDC and PCMCI maintained relatively high *F*_1_-values across most coupling strengths, except for gPDC at 1,000 samples and coupling strength 10, where median *F*_1_ dropped to 0 across all SNR levels. Increasing sample size had contrasting effects across methods. While mTE generally benefited from larger sample sizes at low SNR, gPDC and PCMCI showed reductions in *F*_1_ with increasing sample size at SNR 1 and 3. For gPDC, this reduction was observed at coupling strengths of 30 and above, with median *F*_1_ around 0.8, whereas PCMCI showed a more general decline.

**Figure 3:**
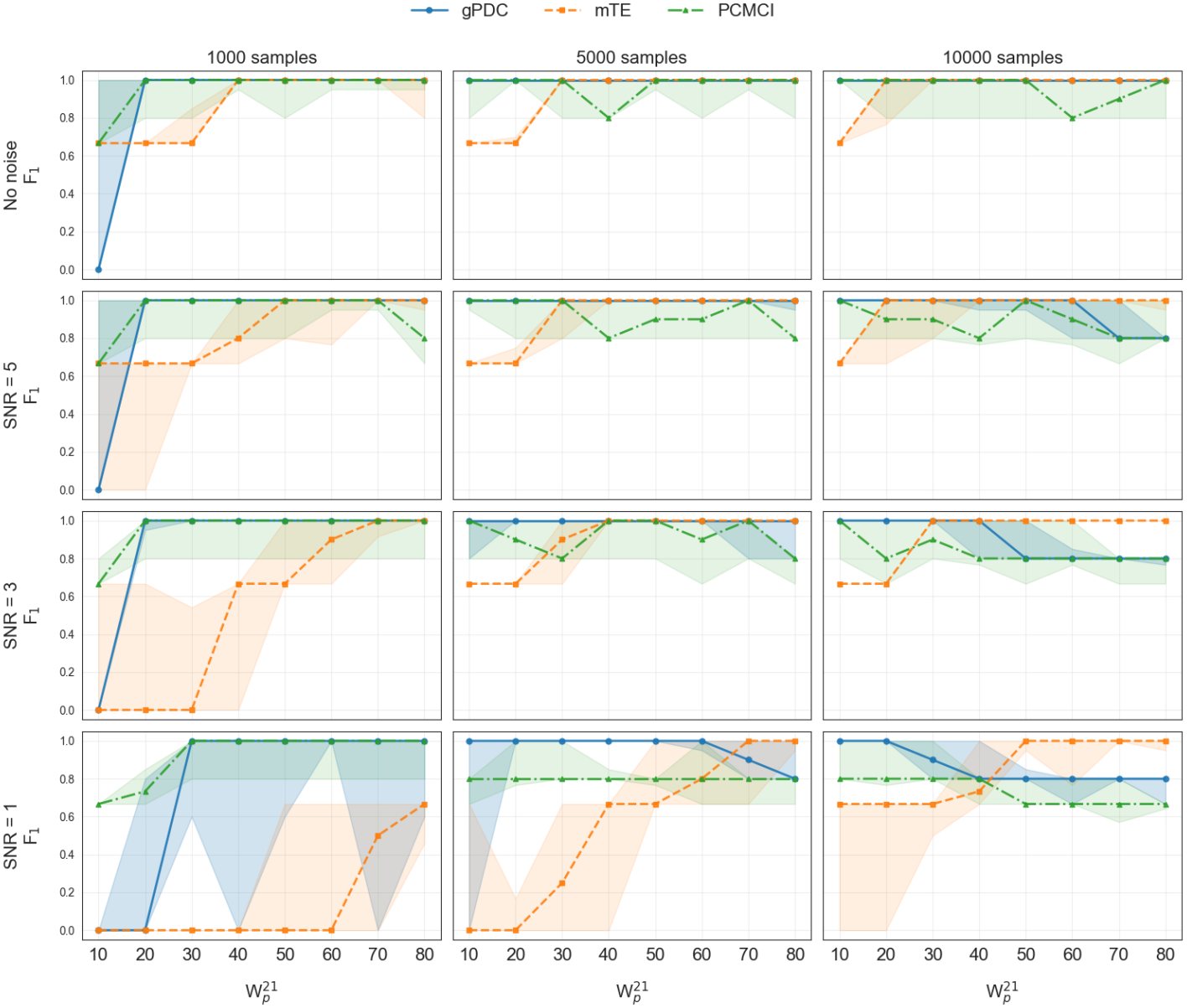
Effect of increasing excitatory coupling strength on the performance of gPDC, mTE and PCMCI in a model of three interconnected regions.

Precision and specificity showed contrasting behavior across methods as coupling strength increased (Supplementary Figures 1-3). mTE maintained near-perfect precision and specificity across most conditions, whereas both gPDC and PCMCI exhibited reduced precision and specificity at stronger coupling strengths, particularly at low SNR levels and larger sample sizes. This effect was most apparent at SNR 1 and 10,000 samples, where gPDC precision decreased from approximately 1 to 0.65 and PCMCI precision from 0.65 to 0.5 as coupling strength increased. In contrast, mTE precision was generally equal to 1, except at low SNR and weak coupling strengths where values ranged between 0 and 1. Similar trends were observed for specificity.

Recall showed an opposite pattern. While gPDC and PCMCI achieved recall values close to 1 in most conditions, mTE recall increased strongly with coupling strength, particularly at low SNR. For example, at SNR 1 and 5,000 samples, mTE recall increased from approximately 0 to 1 across coupling strengths from 20 to 60. The main exception was gPDC at 1,000 samples and coupling strength 10, where recall remained 0 across SNR levels, while PCMCI achieved a recall of approximately 0.5 under the same conditions.

#### 4.1.2 Input mean affected all methods, while sample size and SNR also influenced mTE

Increasing the input mean value resulted in lower median *F*_1_-values for mTE and gPDC, whereas such behavior was seen with PCMCI only at 1,000 samples (Figure 4). For sample sizes 5,000 and 10,000, the median *F*_1_-values for PCMCI fluctuated between 0.7 and 1 across different input mean values. For mTE, increasing the sample size and SNR generally improved *F*_1_ performance. In fact, for a sample size of 1,000 at SNR 1, the median *F*_1_-value was 0 across all input mean values, compared to no-noise condition, where the median *F*_1_-values ranged between 0.6 and 1. For gPDC increasing the sample size to 5,000 or 10,000 was associated with lower *F*_1_-values at no noise, SNR 5 and SNR 3 levels, ranging between 0.5 and 1, while for 1,000 samples at the same SNR levels the range was between 0.6 and 1 across input values. Overall, SNR had a very small effect on median *F*_1_-values for gPDC and PCMCI.

**Figure 4:**
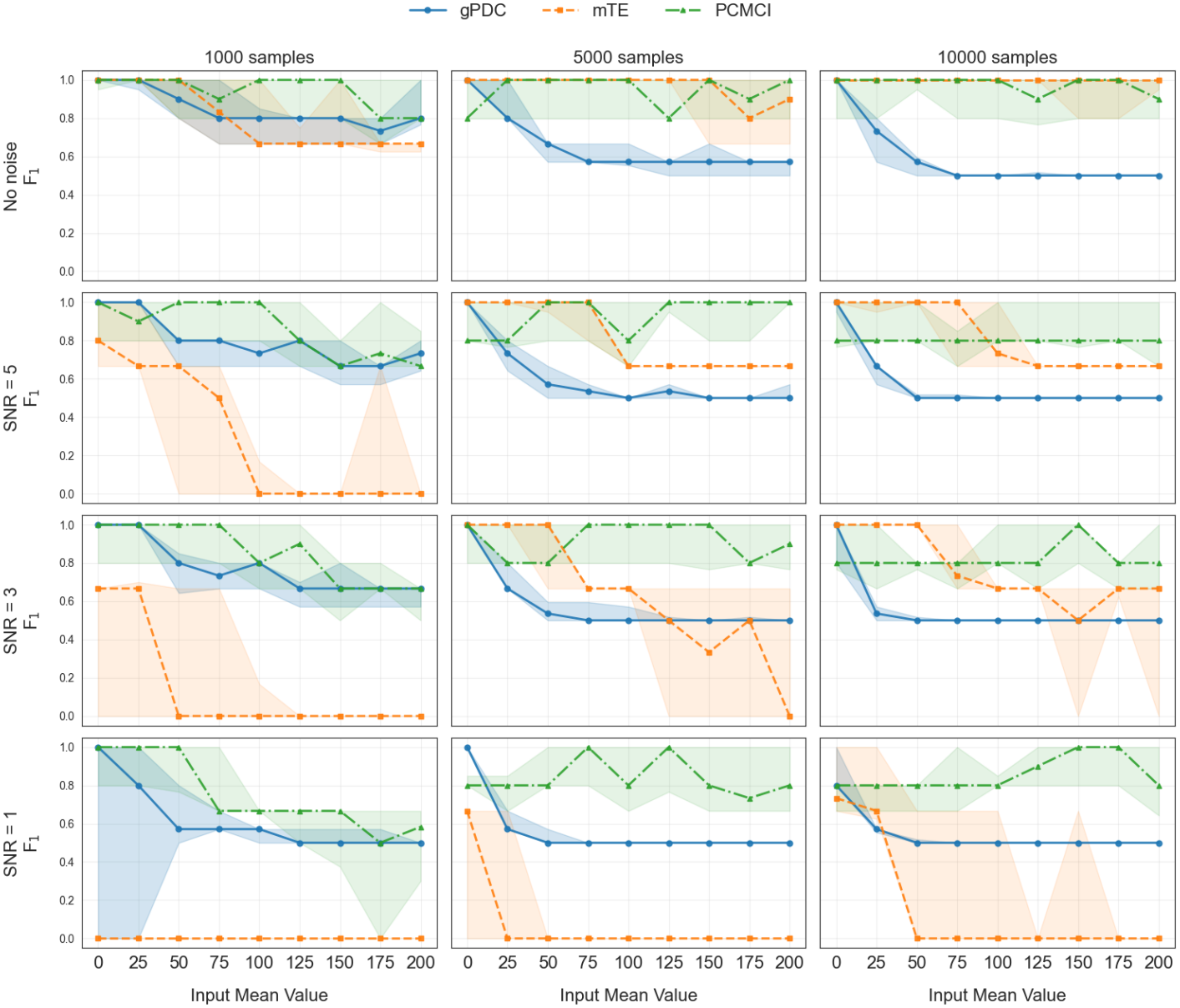
Effect of increasing mean value of the input noise of the extended Jansen-Rit NMM on the performance of gPDC, mTE and PCMCI in a model of three interconnected regions.

The effects of input mean on performance differed across methods (Supplementary Figures 4-6). Increasing input mean generally reduced precision and specificity for gPDC, while PCMCI was affected mainly by SNR and sample size rather than input mean. mTE showed reduced precision at higher input mean values, particularly under low SNR and small sample size conditions. For gPDC, precision decreased from approximately 1 to 0.3 across input mean values, with specificity following a similar trend. In contrast, PCMCI precision and specificity remained relatively stable across input mean values.

Recall was primarily affected for mTE. Increasing input mean reduced recall, particularly at lower SNR levels. For example, at SNR 3 and 5,000 samples, median recall decreased from 1 to 0 as input mean increased. In contrast, recall values for gPDC and PCMCI remained largely unchanged across input mean values.

#### 4.1.3 PCMCI sensitive to noise power density, while mTE and gPDC more robust at high SNR

For mTE and gPDC, the effect of noise power density on *F*_1_ performance was generally negligible (Figure 5). However, under low-SNR conditions, gPDC exhibited reduced median *F*_1_-values, particularly at SNR 1. PCMCI showed more variability, with median *F*_1_-values ranging between 0.7 and 1 across noise power density levels and conditions. For most conditions, mTE and gPDC maintained median *F*_1_-values of 1 across all noise power density values. For mTE, the main exception was at SNR 1, where the median *F*_1_-values increased with increasing noise power density. In addition, larger sample sizes at SNR 1 resulted in median *F*_1_-values of 1 across most noise power density values. For PCMCI and gPDC, increasing sample size tended to lower median *F*_1_-values at higher noise power density levels. This trend was evident across all SNR-values, except under no-noise condition.

**Figure 5:**
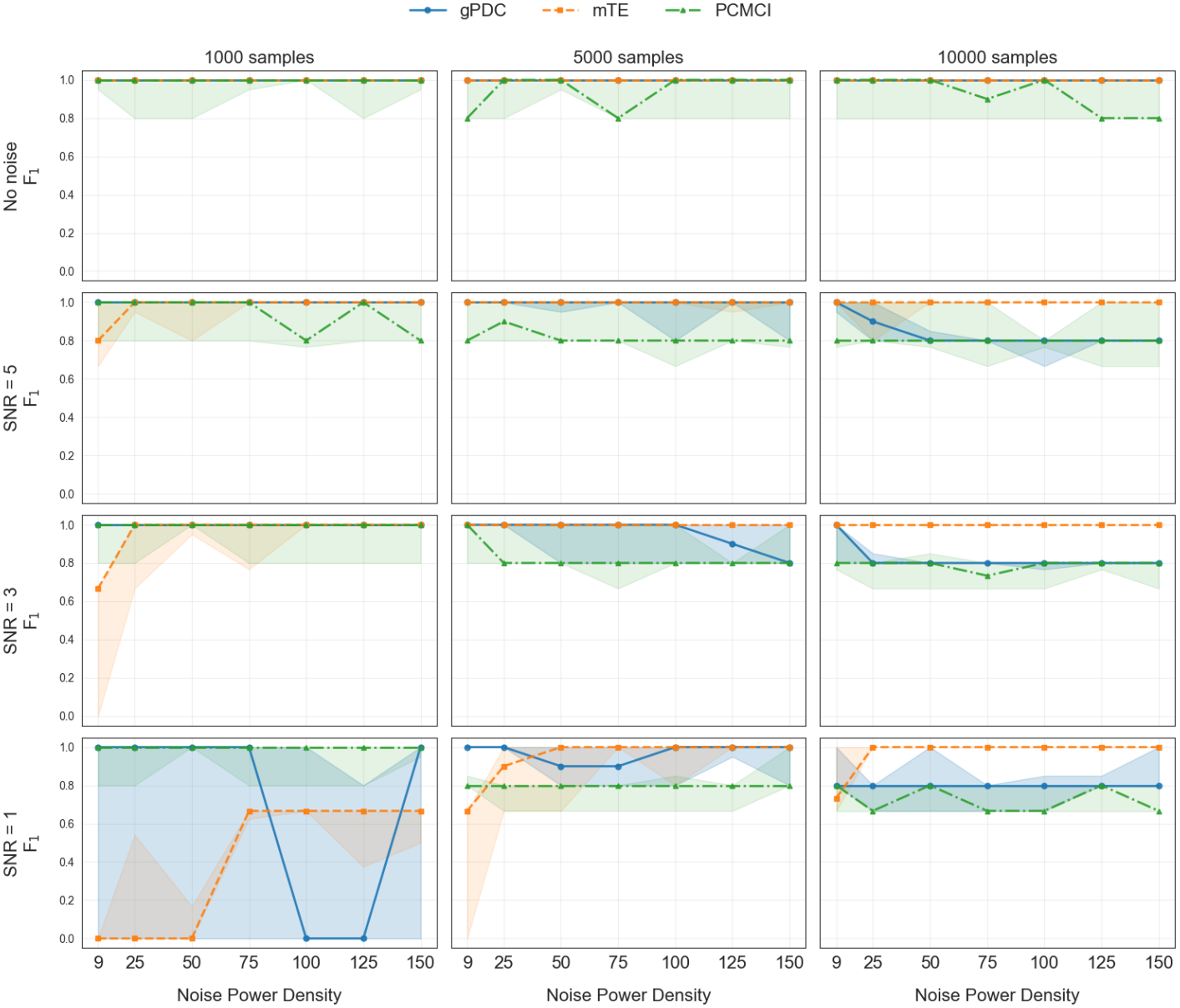
Effect of standard deviation value of the input noise on the performance of gPDC, mTE and PCMCI in a model of three interconnected regions.

The effects of noise power density on precision, specificity, and recall were generally small (Supplementary Figures 7-9). mTE showed little variation in any metric across noise power density values. In contrast, gPDC and PCMCI were affected primarily by sample size and SNR rather than noise power density. For both methods, larger sample sizes and lower SNR levels resulted in reduced precision and specificity across the tested noise power density values. For example, at SNR 3 and 10,000 samples, gPDC showed median precision and specificity values of approximately 0.65 and 0.85, respectively. Recall remained largely stable across noise power density values for all methods.

### 4.2 Large network – NMM-simulations

#### 4.2.1 All methods affected by network size, density, samples and SNR for CS 25-45

Increasing network size and network density reduced the *F*_1_ performance of all methods in large network NMM simulations. At 5 % density (Figure 6), for 20 and 40 node networks with more than 1,000 samples and an SNR above 1, all three methods achieved consistently high performance, with median *F*_1_-values ranging from 0.8 to 1. However, as network density increased, the median *F*_1_-values for 40 node networks decreased to between 0 and 0.6 for 10 % density (Figure 7) and between 0 and 0.25 for 20 % density (Figure 8)across all methods. mTE was most strongly affected by increased network size and density, resulting in lowest median *F*_1_-values for 40 and 60 node networks for density higher than 5 %. gPDC and PCMCI showed comparable performance across network sizes and densities, except at 20 % density, where gPDC maintained non-zero median *F*_1_-values for a 40 node network at 5,000 and 10,000 samples under noisy conditions.

**Figure 6:**
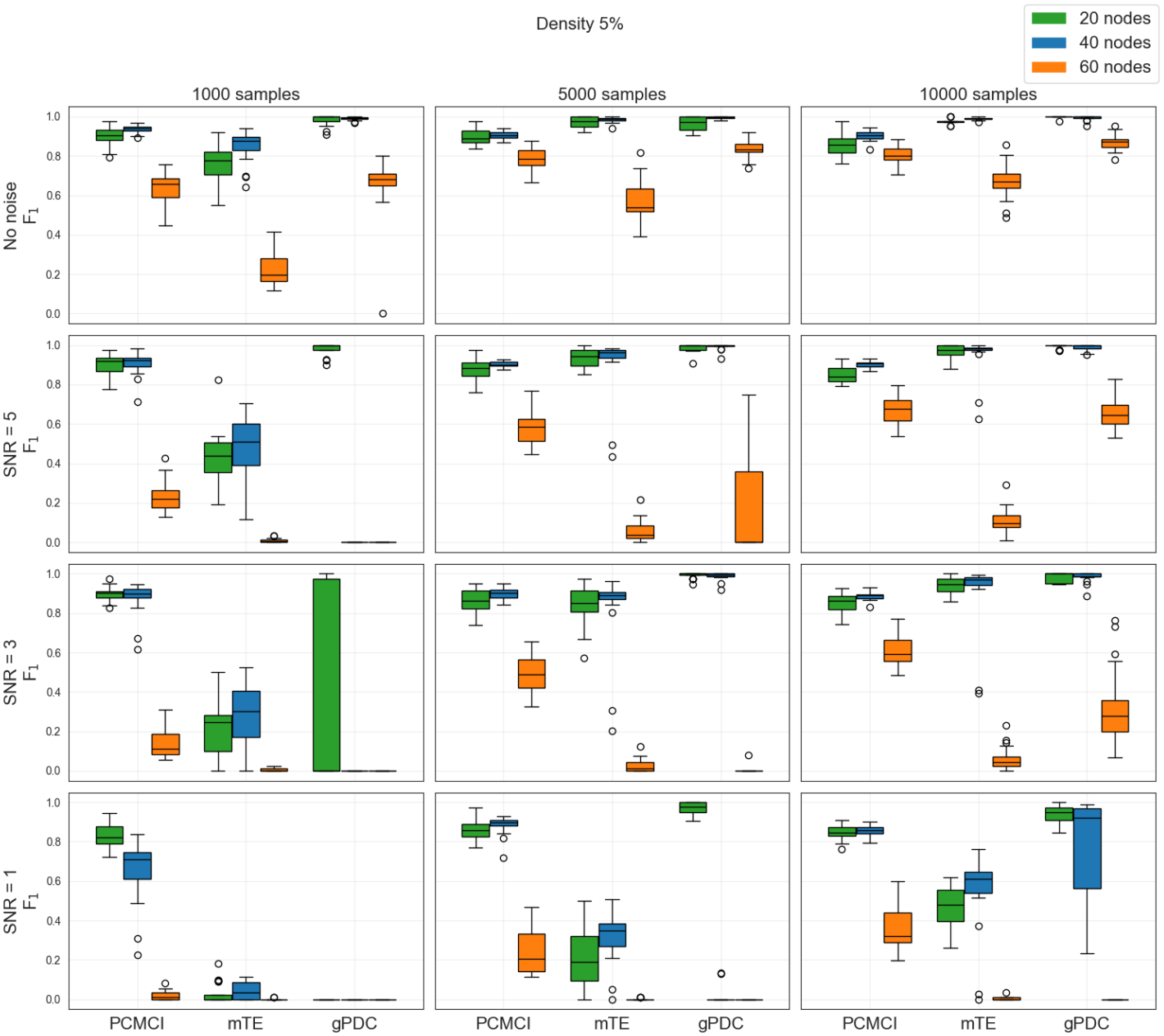
NMM-simulation results for 5 % connection density for coupling strength 25-45. The connectivity analysis was performed for four different SNR conditions (no noise, SNR 5, SNR 3 and SNR 1) and three sample sizes (1000, 5000 and 10000 samples). Each subfigure presents the performance of PCMCI, mTE and gPDC for three different network sizes (20, 40 and 60 nodes).

**Figure 7:**
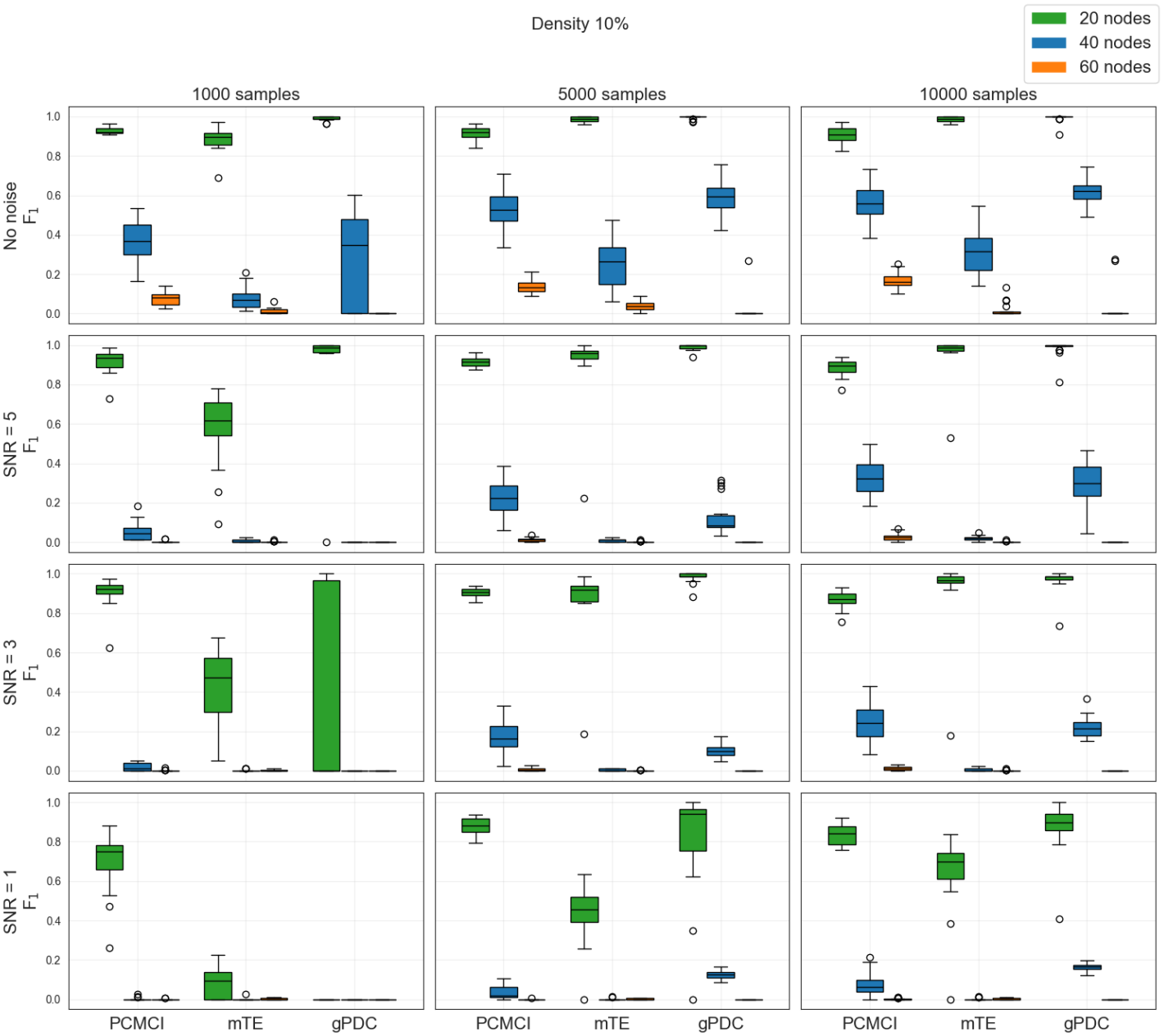
NMM-simulation results for 10 % connection density for coupling strength 25-45. The connectivity analysis was performed for four different SNR conditions (no noise, SNR 5, SNR 3 and SNR 1) and three sample sizes (1000, 5000 and 10000 samples). Each subfigure presents the performance of PCMCI, mTE and gPDC for three different network sizes (20, 40 and 60 nodes).

**Figure 8:**
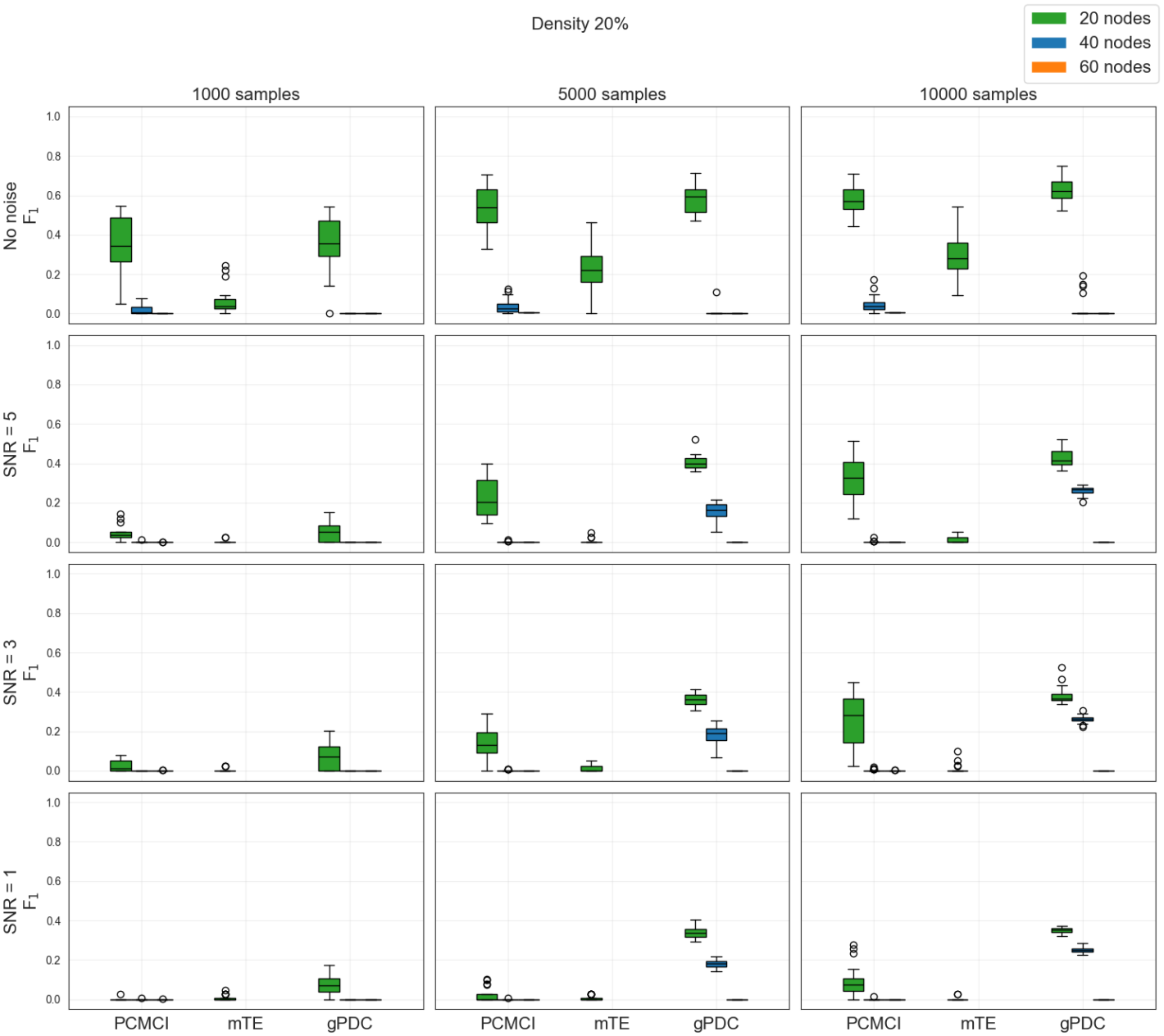
NMM-simulation results for 20 % connection density for coupling strength 25-45. The connectivity analysis was performed for four different SNR conditions (no noise, SNR 5, SNR 3 and SNR 1) and three sample sizes (1000, 5000 and 10000 samples). Each subfigure presents the performance of PCMCI, mTE and gPDC for three different network sizes (20, 40 and 60 nodes).

SNR affected all methods; however, mTE exhibited a stronger performance decline with decreasing SNR than gPDC and PCMCI, particularly as network size and density increased. Increasing sample size generally improved *F*_1_ performance for all methods at low network density and size. However, at higher densities, network sizes and low SNR levels, the benefits of additional samples diminished, particularly for mTE. For instance, at 10 % density in a 20 node network at SNR 1, the median *F*_1_-value increased from 0.1 to 0.7 as the sample size increased from 1,000 to 10,000. For the same condition, gPDC showed a marked improvement between 1,000 and 5,000 samples, with the median *F*_1_-value increasing from 0 to above 0.9 and remaining approximately 0.9 for 10,000 samples. In contrast, PCMCI showed only a modest improvement, with median *F*_1_-value increasing from above 0.7 to above 0.8 under the same condition. However, for 40 and 60 nodes, the performance improves only slightly for gPDC and PCMCI in the same condition, while no improvement was observed for mTE across sample sizes.

The effects of network size and density on precision differed across methods (Supplementary Figures 10-18). Increasing network size and density generally reduced precision, particularly for gPDC and mTE under lower SNR levels. This effect became more pronounced in larger networks, especially for 60 node networks at densities of 10 % and above, where precision values approached zero regardless of SNR. In contrast, PCMCI was more robust to changes in network size, density, sample size, and SNR, although performance also deteriorated in larger and denser networks. For example, at 10,000 samples and 5 % density, median precision values for all methods were generally between 0.5 and 0.9 across SNR levels, whereas at 10 % density the precision range widened to between 0 and 0.9 for 60 node networks.

Specificity was largely unaffected for mTE and PCMCI, both maintaining high values across most conditions. In contrast, gPDC showed decreasing specificity as network density increased, particularly at lower SNR levels. The strongest reductions were observed for densities of 10 % and 20 % for 20 and 40 node networks, where specificity declined further with increasing sample size and decreasing SNR.

Recall showed an opposite pattern. mTE was the most sensitive to increases in network size and density and decreases in SNR. For example, at 10,000 samples and 40 nodes, median recall decreased from approximately 1 to 0.4 as SNR decreased at 5 % density, while remaining close to zero at 10 % density. In contrast, gPDC and PCMCI generally maintained higher recall values, median recall remaining at 1 for 40 node network at 5 % density and 10,000 samples across SNRs, although both methods also showed reduced recall in denser networks. Increasing sample size and SNR generally improved recall for all methods.

#### 4.2.2 All methods affected by network size, density, samples and SNR for CS 55-70

For signals simulated with strong coupling strength, the network size and network density had a strong effect on the *F*_1_ performance of all methods in large network NMM simulations. Under no-noise condition, for 10,000 samples in the 20 node networks, all methods had median F1-values ranging from 0.8 to 1 at 5 % (Figure 9), 0.6 to 0.8 at 10 % (Figure 10) and 0.1 to 0.4 at 20 % (Figure 11). Under the same condition, a more pronounced decrease was observed in the 40 and 60 node networks, as already at 10 % all methods had median *F*_1_-values ranging from 0 to 0.3 for both network sizes. At 20 %, only gPDC maintained non-zero median *F*_1_-values for 10,000 samples under noisy conditions for the 40 node network, while for the 60 node network the median *F*_1_-value was 0 for all methods across conditions.

**Figure 9:**
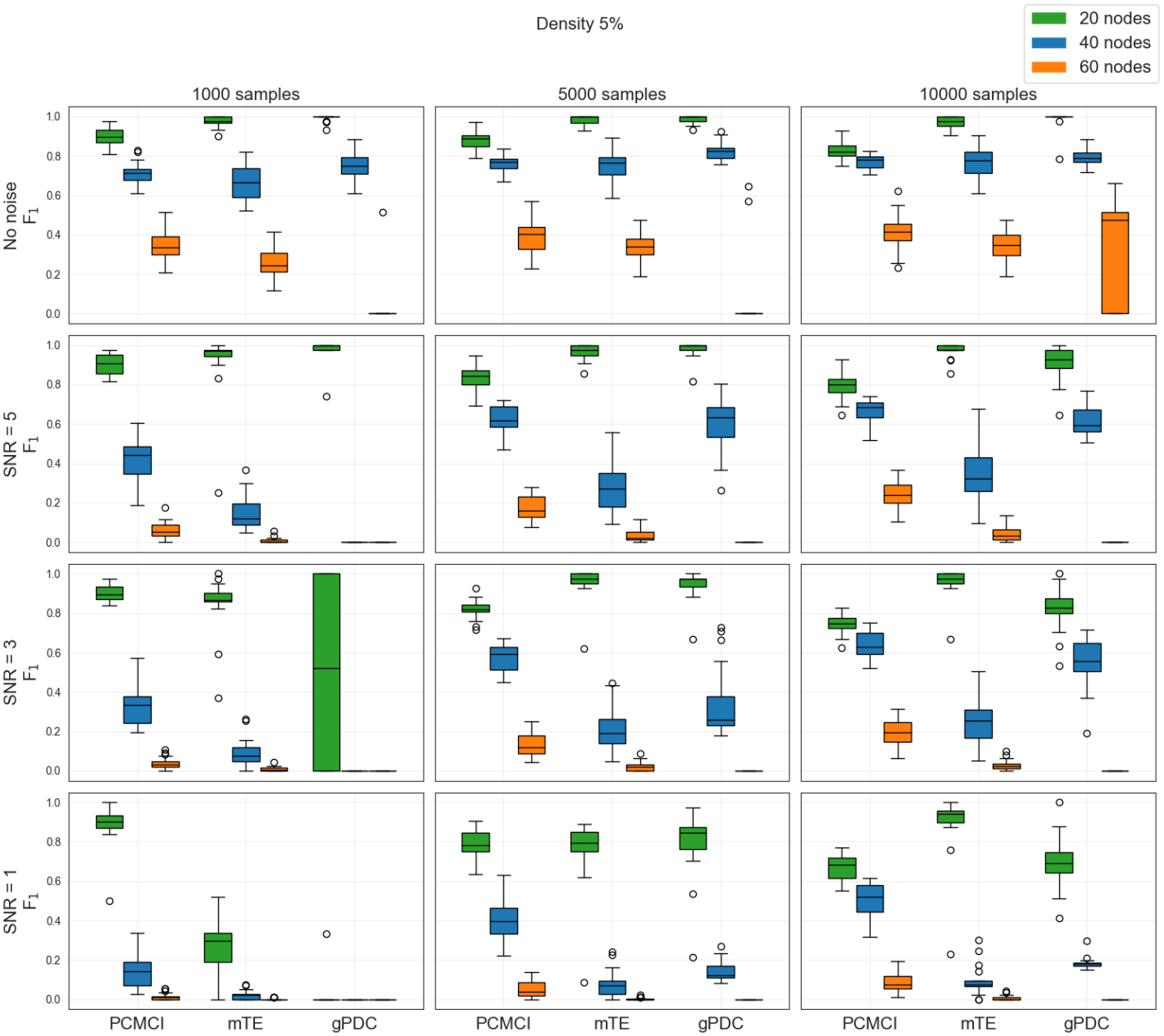
NMM-simulation results for 5 % connection density for coupling strength of 55-70. The connectivity analysis was performed for four different SNR conditions (no noise, SNR 5, SNR 3 and SNR 1) and three sample sizes (1000, 5000 and 10000 samples). Each subfigure presents the performance of PCMCI, mTE and gPDC for three different network sizes (20, 40 and 60 nodes).

**Figure 10:**
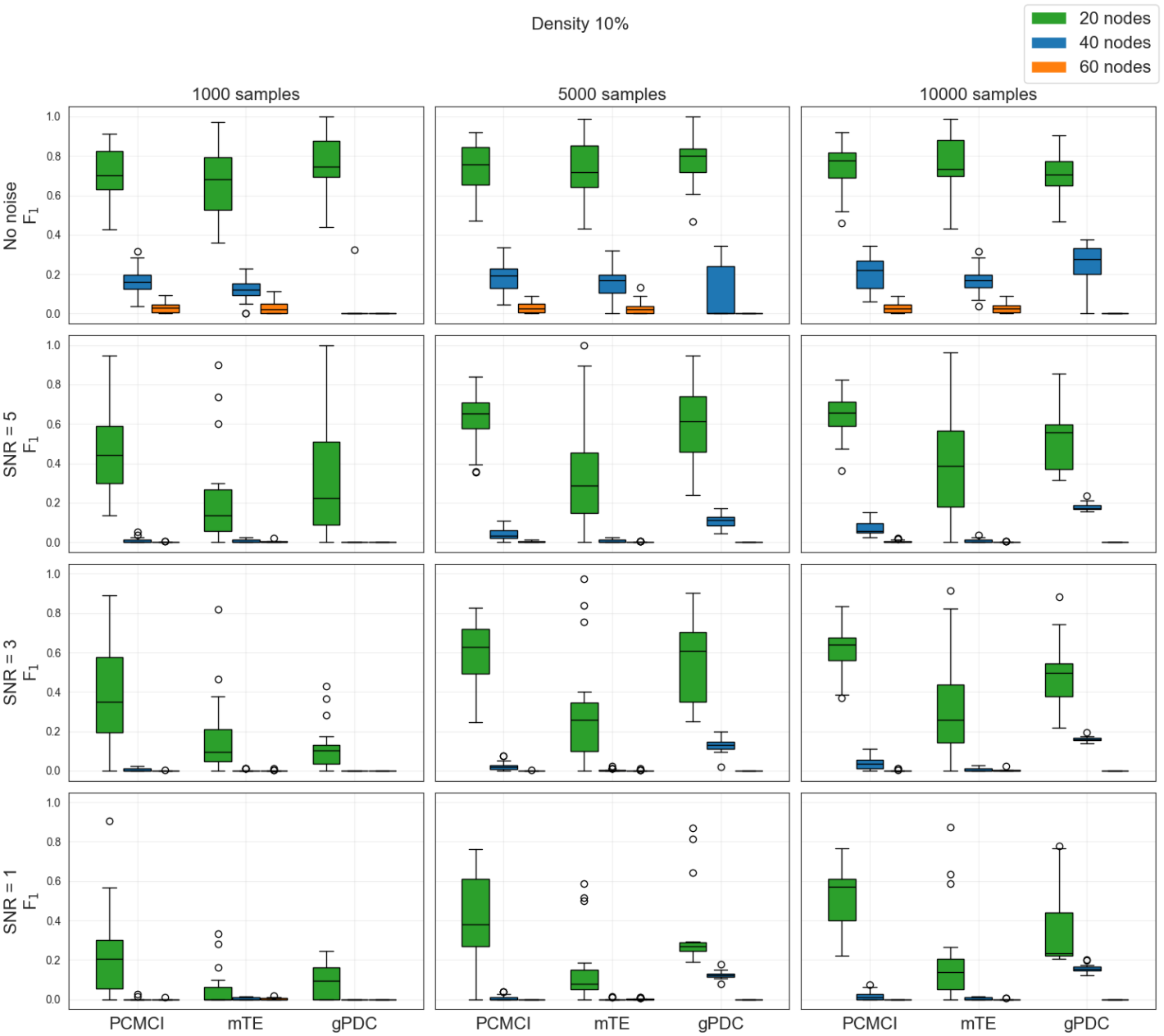
NMM-simulation results for 10 % connection density for coupling strength of 55-70. The connectivity analysis was performed for four different SNR conditions (no noise, SNR 5, SNR 3 and SNR 1) and three sample sizes (1000, 5000 and 10000 samples). Each subfigure presents the performance of PCMCI, mTE and gPDC for three different network sizes (20, 40 and 60 nodes).

**Figure 11:**
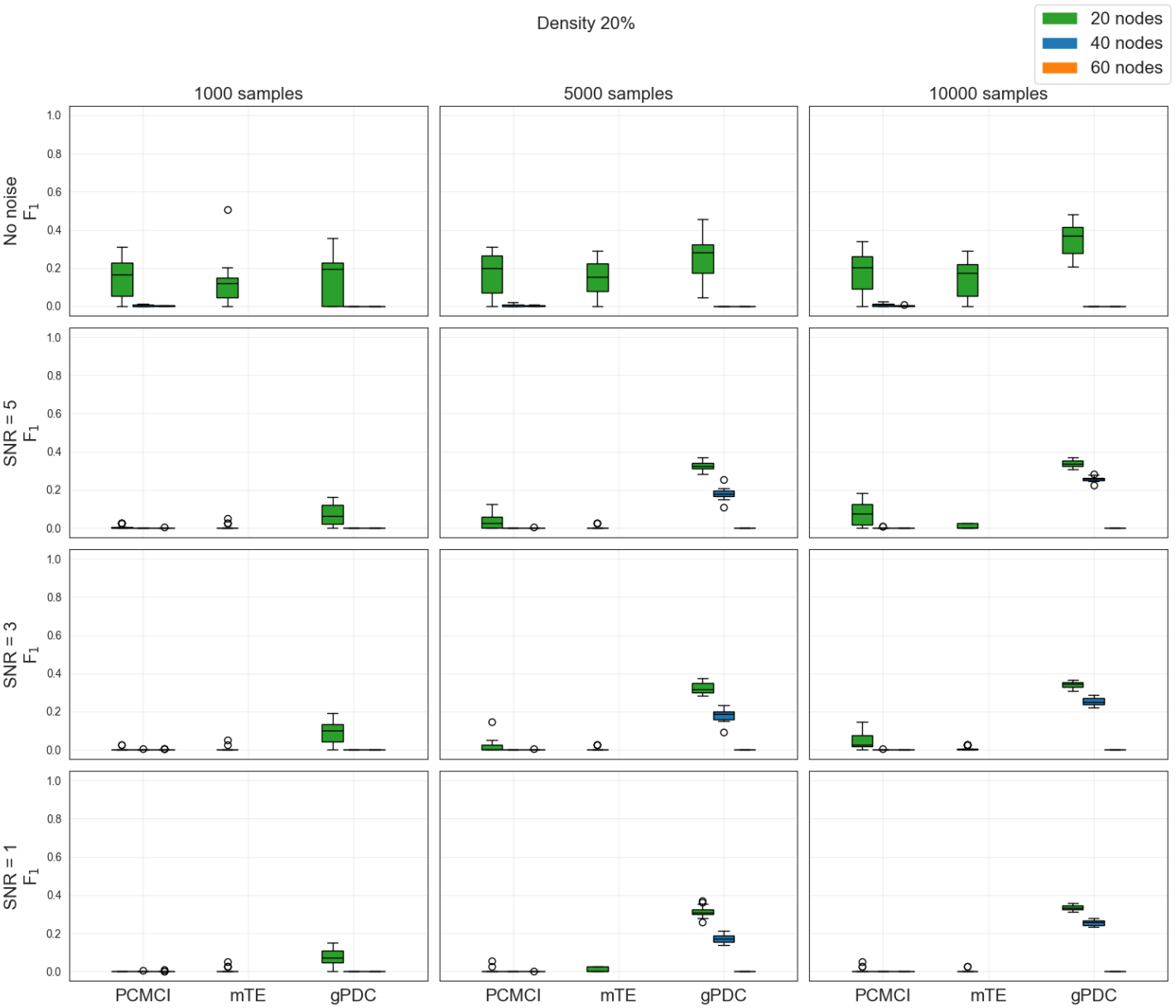
NMM-simulation results for 20 % connection density for coupling strength of 55-70. The connectivity analysis was performed for four different SNR conditions (no noise, SNR 5, SNR 3 and SNR 1) and three sample sizes (1000, 5000 and 10000 samples). Each subfigure presents the performance of PCMCI, mTE and gPDC for three different network sizes (20, 40 and 60 nodes).

The effect of SNR depended on the size and density of the network. At 5 %, for the 20 node network, decreasing SNR level affected mainly PCMCI and gPDC, particularly at 10,000 samples. In contrast, mTE remained relatively stable under all conditions except at SNR 1, where the median *F*_1_-value decreased compared to other SNR levels, specifically at 1,000 samples. However, a different pattern emerged for the 40 node network. Under noisy conditions, mTE exhibited a reduction in median *F*_1_-values. Although the median *F*_1_-values of gPDC and PCMCI also decreased, both methods outperformed mTE. The same trend was also observed at higher densities (10 % and 20 %) for 10,000 samples, where mTE showed lower *F*_1_ performance under noisy conditions than PCMCI and gPDC.

The effect of sample size varied across methods. The median *F*_1_-values of mTE increased with sample size, although this effect was less pronounced at high SNR levels at 5 % density for the 20 node network. In contrast, PCMCI showed decreasing median *F*_1_-values for larger sample sizes at 5 % density in the 20 node network. However, for larger and denser networks, the median *F*_1_-values remained stable or increased with increasing sample size. Similarly, gPDC showed decreasing median *F*_1_-values as sample size increased from 5,000 to 10,000 for 20 node networks at 5 % and 10 % density. However, under all other network size and density conditions, median *F*_1_-values generally increased with increasing sample size.

The effects of network size and density on precision, specificity, and recall differed across methods (Supplementary Figures 19-27). For precision, increasing network size and density generally reduced performance, with gPDC showing the strongest reduction, particularly at densities of 10 % and 20 %. For instance, at 10 % density and 10,000 samples, gPDC had median precision values between a range 0.1 and 0.6 across SNRs for 20 nodes, while for mTE the range was 0.6 and 1 and for PCMCI 0.7-0.8. In contrast, mTE was the least affected in sparse 20 node networks (5 % density). For mTE increasing sample size generally improved precision, while in most conditions for gPDC and PCMCI the precision values decreased, particularly for 20 node networks.

Specificity remained high for mTE and PCMCI across most conditions. In contrast, gPDC showed decreasing specificity with decreasing SNR, and higher sample sizes were associated with lower specificity values, particularly in 20 and 40 node networks at densities of 10 % and 20 %, recall decreasing to less than 0.2 at lowest. These effects were less pronounced at 5 % density.

Recall decreased with increasing network size and density for all methods. mTE generally exhibited the lowest recall values, except for 60 nodes, where gPDC had recall values of 0 for SNRs 1, 3 and 5. For 20 and 40 nodes gPDC maintained comparable or the highest recall, particularly at 20 % density, where recall values for gPDC increased from 0.3 to 0.85 at 10,000 samples for 20 nodes with decreasing SNR. In contrast, for lower densities, SNR had an opposite effect for gPDC. However, for mTE and PCMCI, low SNR resulted in reduced recall values, approaching zero in dense networks.

### 4.3 Large network – MVAR-simulations

#### 4.3.1 Effects of network size, density, sample size and SNR comparable across methods

To provide reference to NMM-simulations, results with linear, stationary MVAR-simulations show that all methods performed comparably as increasing network size and density had a systematic effect on the median *F*_1_-values. Increasing the network size lead to smaller median *F*_1_-values but the level of decrease was more affected by the density of the network. For instance, under no-noise condition at 5 % density (Figure 12) for 10,000 samples, all methods had median *F*_1_-values ranging from 0.9 to 1 across all network sizes. For the same condition at 20 % density (Figure 14), the median *F*_1_-values ranged between 0.6 and 0.9. The median *F*_1_-values decreased also across SNR levels and sample sizes. For instance, at 10 % density (Figure 13), the median *F*_1_-values ranged between 0 and 0.2 for 40 node networks at SNR 1 and for 1,000 samples across methods, while for 10,000 samples the values were between 0.7 and 0.8. Under no-noise condition, the same condition for 1,000 samples had median *F*_1_-values between 0.4 and 0.6 and for 10,000 the values were between 0.8 and 0.9.

**Figure 12:**
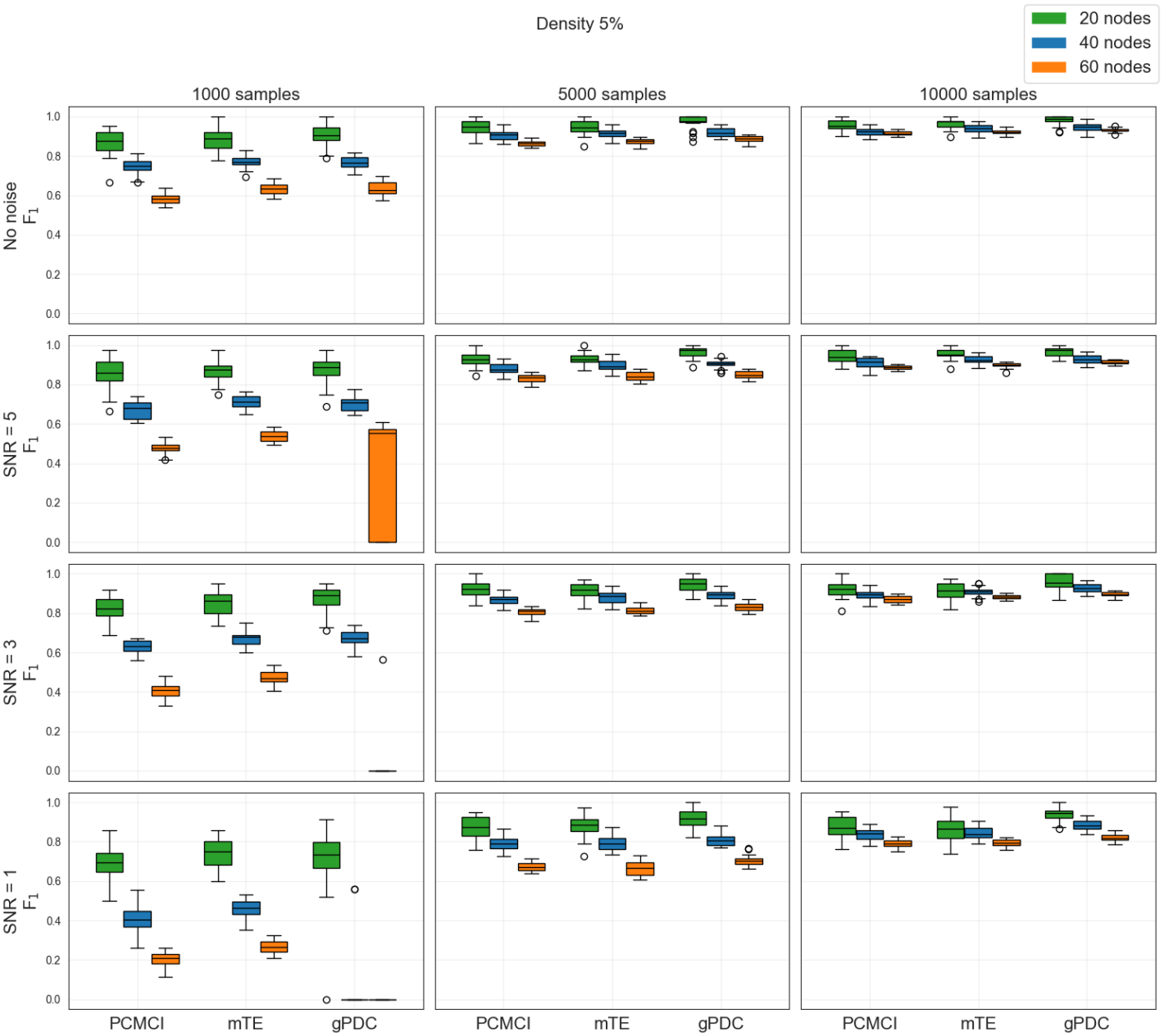
MVAR-simulation results for 5 % connection density. The connectivity analysis was performed for four different SNR conditions (no noise, SNR 5, SNR 3 and SNR 1) and three sample sizes (1000, 5000 and 10000 samples). Each subfigure presents the performance of PCMCI, mTE and gPDC for three different network sizes (20, 40 and 60 nodes).

**Figure 13:**
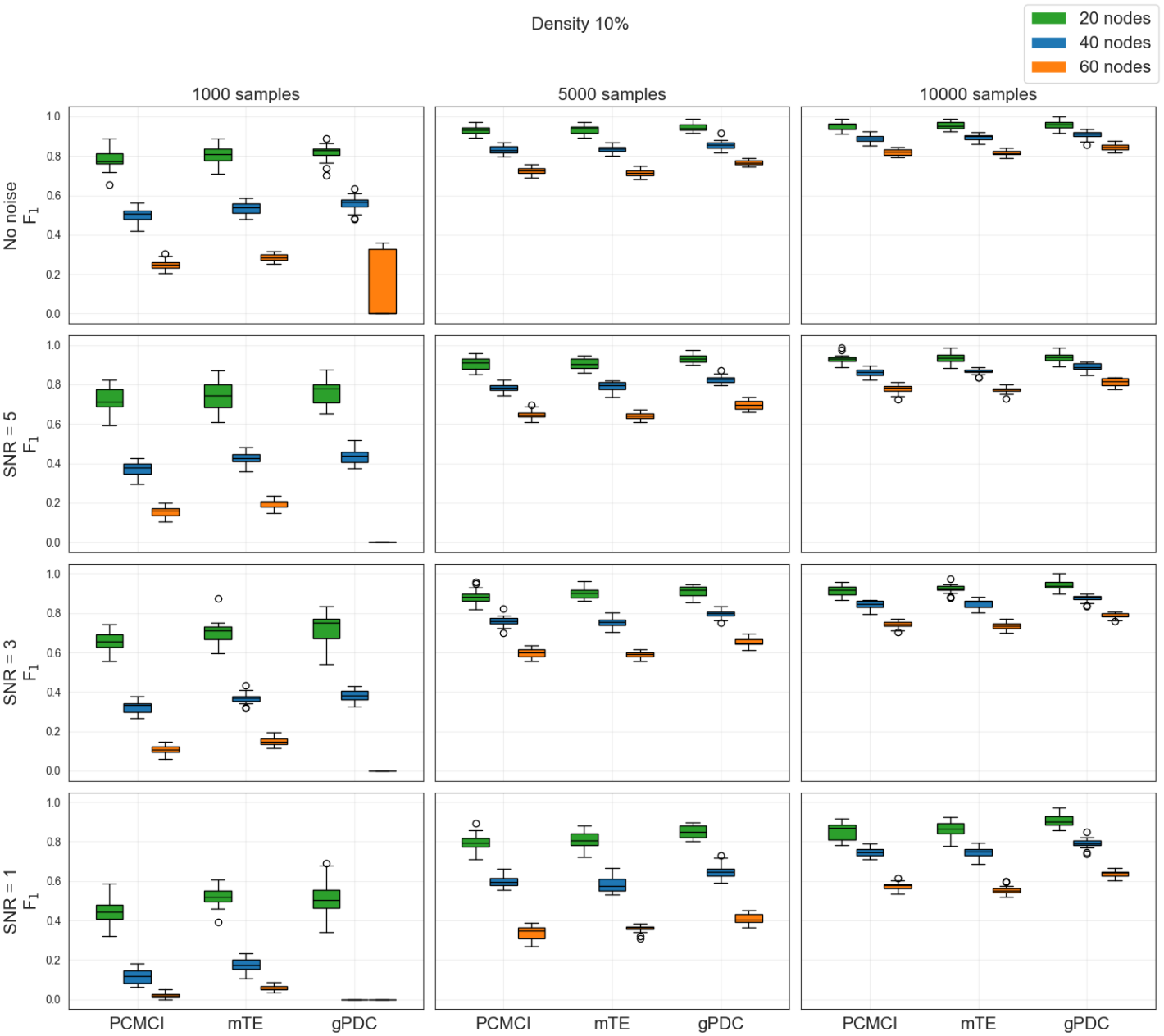
MVAR-simulation results for 10 % connection density. The connectivity analysis was performed for four different SNR conditions (no noise, SNR 5, SNR 3 and SNR 1) and three sample sizes (1000, 5000 and 10000 samples). Each subfigure presents the performance of PCMCI, mTE and gPDC for three different network sizes (20, 40 and 60 nodes).

**Figure 14:**
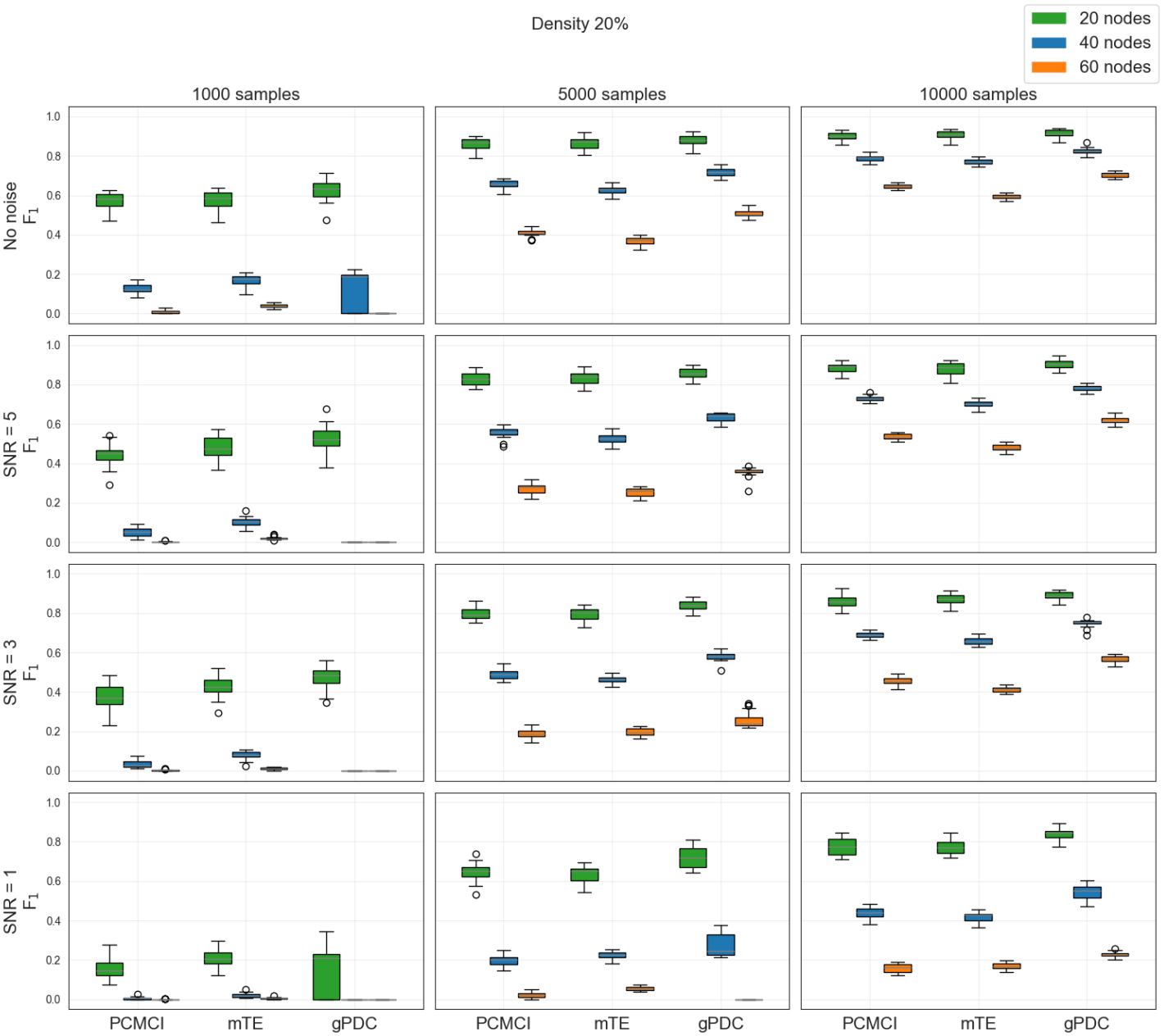
MVAR-simulation results for 20 % connection density. The connectivity analysis was performed for four different SNR conditions (no noise, SNR 5, SNR 3 and SNR 1) and three sample sizes (1000, 5000 and 10000 samples). Each subfigure presents the performance of PCMCI, mTE and gPDC for three different network sizes (20, 40 and 60 nodes).

Precision, specificity, and recall exhibited similar trends across methods (Supplementary Figures 28-36). Precision remained high as the median precision values stayed within range 0.8-1 for 5,000 and 10,000 samples in all network sizes, densities and SNRs. Only exception was at 1,000 samples, were the values varied more particularly at higher densities and network sizes. In contrast, specificity remained consistently high at value of 1 across all conditions for all methods. Recall was most affected by network density as the values decreased with higher density, particularly for low SNR. Higher sample sizes generally improved recall performance.

## 5 Discussion

We compared gPDC, mTE and PCMCI using NMM and MVAR simulations across varying coupling strength, sample size, noise conditions and network dimensionality, of which particularly the effect of high density has remained understudied. The inclusion of NMM simulations enabled evaluation under more realistic EEG-like dynamics than MVAR-model, while extending previous work to larger and denser networks. Overall, method performance depended strongly on both network dimensionality and the underlying signal dynamics.

### 5.1 Effect of network dimensionality

For large scale NMM-simulations, we found that increasing the density of connections and network size decreased the performance of all three methods. Precision, specificity and recall indicated that the decline in performance of PCMCI and mTE with increasing network dimensionality was primarily driven by an increase in false negatives rather than false positives. This is consistent with the conservative false-positive control implemented by PCMCI, which has previously been shown to reduce sensitivity in high-dimensional settings (Runge et al., 2019). Similarly, family-wise error control in mTE becomes increasingly conservative as the number of variables increases (Novelli et al., 2019) but consistent with previous work by Novelli and Lizier (2021), we observed improved recall for sparse networks at higher sample size. However, this benefit largely disappeared at higher network densities, suggesting that increasing sample size alone cannot fully overcome the effects of high dimensionality in dense NMM networks. This interpretation is supported by Subramaniyam et al. (2021), who showed that increasing network density reduced multiple bipartite ordinal partition transition networks (M-OPTN) performance despite optimized threshold selection, largely due to the pruning of true positives alongside false positives in dense networks, particularly at high noise levels. Together, these findings suggest that current multivariate methods, including M-OPTN, mTE and PCMCI, remain challenged by the high dimensionality induced by network density.

In contrast to PCMCI and mTE, the decrease in gPDC performance was mainly associated with false positives rather than false negatives. This was reflected by precision values that were often lower than recall, particularly in networks containing 20–40 nodes. Our gPDC implementation tests for significance of links by building a null distribution from surrogate data and thresholding the obtained p-values with set significance level of 5 %. In the end, however, gPDC does not use family-wise error control strategies like PCMCI and mTE. Therefore, increasing the dimensionality may attribute to higher number of spurious connections, which are not pruned away with surrogate testing and significance thresholding. This may explain why precision deteriorated as network size and density increased, despite recall remaining relatively high in several conditions.

Previous studies have shown that mTE achieves high precision and recall in large sparse nonlinear networks (Novelli et al., 2019). Consistently, we observed good mTE performance in sparse networks (5 % density), particularly under stronger coupling. However, in contrast to the suggestion by Novelli and Lizier (2021) that nonlinear estimation may improve performance in neural mass model simulations, our results show that even with the KSG estimator, mTE performs poorly in networks larger than 20 nodes and denser than 5 %. This suggests that estimator choice alone cannot explain the reduced performance of mTE in neural mass models, and that network dimensionality and underlying dynamics may also play an important role.

Overall, PCMCI-ParCorr and gPDC performed comparably to, or better than, mTE in NMM simulations, particularly in networks larger than 20 nodes. Although somewhat unexpected, this finding is consistent with previous observations that linear regression-based conditional independence tests can have higher statistical power than non-parametric alternatives when interactions are predominantly linear or approximately linear (Runge et al., 2019). In addition, in nonlinear cases, such as NMM-simulation for coupling strength of 55-70, the KSG-estimator for mTE may be strongly affected by dimensionality, resulting in lower performance for mTE. In contrast, the effect of network dimensionality was substantially weaker in MVAR simulations, where all methods achieved comparable performance. The weaker effect of dimensionality in the MVAR simulations may be partly attributable to the linear interactions generated by the model, although the contribution of other differences between the simulation types remains unclear. Such dynamics are likely to favor methods based on linear assumptions, including PCMCI-ParCorr and gPDC, while also benefiting mTE when estimated using Gaussian estimator. Consequently, the marked performance differences observed in NMM simulations were largely absent in MVAR simulations.

### 5.2 Effect of coupling and signal dynamics

Beyond network dimensionality, method performance was also influenced by coupling strength and the underlying signal dynamics. In particular, stronger coupling was associated with reduced reconstruction accuracy in larger NMM networks, although the dynamical mechanisms underlying this effect remain unclear.

#### 5.2.1 Effect of coupling strength

The performance of mTE improved with increased coupling strength in small networks but deteriorated in larger networks (40 and 60 nodes). This suggests that the benefit of stronger interactions may be outweighed by network-wide synchronization when dimensionality becomes sufficiently high. It is possible that estimation of CMI in large and dense networks is more challenging due to high dimensionality, resulting in lower performance. Another possible explanation is that the reduction could be a consequence of wider synchronization within the network and thus may result in inflated CMI values for the surrogate signal sets required in the maximum or minimum statistic test. This combined with large number of network variables may lead to increased number of false negatives and lowered recall. These findings can be considered alongside those of Ursino et al. (2020) who reported an approximately linear increase in bTE values with coupling strength in small networks. However, an increase in TE magnitude does not necessarily imply improved connectivity reconstruction accuracy, as the latter also depends on the ability to distinguish direct from indirect or spurious interactions. Our results suggest that stronger coupling may improve mTE-based reconstruction in small networks, while this benefit can diminish in larger networks.

For PCMCI and gPDC, increasing coupling strength had only a minor effect in small networks. In contrast, both precision and recall declined with increasing coupling strength in large networks. One possible explanation is that stronger coupling shifts the operating regime of the NMM from more linear to nonlinear dynamics, although this hypothesis was not directly tested in the present study. Thus the dynamics produced by the model may be more difficult for PCMCI and gPDC to infer as they are more sensitive to linear links. These findings are consistent with the suggestion by Ursino et al. (2020) that changes observed in connectivity estimates may partly reflect changes in the dynamical regime of the underlying neural populations rather than true changes in coupling.

#### 5.2.2 Effect of input noise

In 3-node NMM simulations, increasing the input mean value reduced mTE reconstruction accuracy at low SNR levels, whereas the effect was weaker in the absence of noise. This agrees with the findings of Ursino et al. (2020), who demonstrated that higher mean inputs drive neural populations toward saturation and reduce information transfer, potentially making true interactions more susceptible to masking by noise. Noise power density had only a limited effect on mTE, reducing performance only at SNR 1 with 1,000 samples. Consistent with Ursino et al. (2020), increased noise may enhance information transfer and thereby improve the detectability of true connections, while larger sample sizes improved performance under lower noise levels.

For gPDC, increasing the input mean value reduced performance, primarily through lower precision and specificity. One possible explanation is that higher mean input shifts the neural mass model toward a more nonlinear operating regime, making the linear assumptions of gPDC less appropriate. This is consistent with the suggestion by Ursino et al. (2020) that autoregressive connectivity measures may struggle to recover causal interactions in strongly nonlinear systems. In contrast, PCMCI was affected more by sample size and SNR than by input mean value, possibly reflecting its stronger false-positive control. Together, these findings suggest that the favorable performance of gPDC in large-scale simulations may depend on the underlying dynamical regime and may diminish as nonlinearity increases.

### 5.3 Effect of sample size and SNR

Larger sample sizes generally improved performance, particularly for the model-free mTE approach, consistent with previous findings (Novelli et al., 2019).

However, the benefit of increasing sample size was smaller under strong coupling, where true links remained detectable even with shorter time series. For PCMCI and gPDC, performance also generally improved with sample size. However, under strong coupling and low-SNR conditions for NMM-simulations, increasing the sample size from 5,000 to 10,000 samples provided little additional benefit and occasionally reduced performance. This may be attributed to noise masking spurious connections at lower sample sizes, whereas with larger sample sizes these connections can become statistically significant, leading to reduced performance.

Reduced SNR negatively affected all methods, particularly in dense NMM networks. Consistent with previous studies (Wang et al., 2014; Karimi and Shamsollahi, 2022), mTE was the most sensitive to noise, likely due to the increased difficulty of estimating probability distributions in noisy high-dimensional settings. PCMCI-ParCorr and gPDC were generally more robust, although both exhibited declining performance as SNR decreased.

### 5.4 Limitations

Several considerations should be taken into account when interpreting these findings. First, the methods were evaluated using simulated signals only. Although simulations provide access to ground-truth connectivity, validations using empirical brain recordings would help establish the generalizability of the findings. Second, in real recordings unobserved common drivers may introduce spurious dependencies and our simulations do not explicitly address the robustness of the methods to such latent influences. Future studies could investigate methods designed to account for latent variables, such as latent-PCMCI (LPCMCI) or fast causal inference (FCI). Third, the NMM simulations included only excitatory connections and randomly generated network topologies rather than biologically realistic architectures, such as small-world networks. In addition, PCMCI was evaluated only with the ParCorr conditional independence test; alternative tests that account for nonlinear dependencies, such as CMI-based tests, may yield different results for nonlinear neural mass model dynamics.

Finally, alternative strategies for selecting conditioning variables were not evaluated. Although mTE and PCMCI incorporate variable-selection procedures, it remains unclear whether approaches such as anatomically informed conditioning or the minimal conditioning-set strategy proposed by Subramaniyam et al. (2021) could improve reconstruction performance in larger and denser networks. Such approaches would also need to be evaluated for their potential to introduce false positives by excluding relevant conditioning variables.

## 6 Conclusions

Taken together, these findings suggest that the impact of network dimensionality is determined not only by the properties of the connectivity estimator but also by the complexity of the underlying signal dynamics. While dimensionality had only a moderate effect for MVAR signals, its impact was considerably stronger for NMM-generated signals. These results indicate that accurate connectivity estimation in large and dense networks remains a major challenge, particularly when realistic signal dynamics are present. Therefore, directed functional connectivity estimates from large and dense networks should be interpreted with care, particularly when the underlying signals are nonlinear or non-Gaussian. In addition, these results indicate that validation with MVAR-signals alone is insufficient and future validation should include simulations whose statistical properties resemble more closely to empirical EEG.

