## Supplementary Material for "Large and Dense Networks Reduce the Performance of Multivariate Directed Functional Connectivity Estimates from EEG: A Simulation study"

#### Contents



**1 Description 2**

**2 Performance of gPDC, PCMCI and mTE for 3-node chain-network 2**

- 2.1 Precision, specificity and recall for varying coupling strengths . . 3
- 2.2 Precision, specificity and recall for varying mean input values . . 6
- 2.3 Precision, specificity and recall for varying noise power densities . 9

**3 Performance of gPDC, PCMCI and mTE for NMM-simulations 11**

- 3.1 Precision, specificity and recall for coupling strength 25-45 . . . . 12
  - 3.1.1 Density of 5 % . . . . 12
  - 3.1.2 Density of 10 % . . . . 15
  - 3.1.3 Density of 20 % . . . . 18
- 3.2 Precision, specificity and recall for coupling strength 55-70 . . . . 20
  - 3.2.1 Density of 5 % . . . . 21
  - 3.2.2 Density of 10 % . . . . 24
  - 3.2.3 Density of 20 % . . . . 27

**4 Performance of gPDC, PCMCI and mTE for MVAR-simulations 29**

- 4.1 Precision, specificity and recall for density of 5 % . . . . 30
- 4.2 Precision, specificity and recall for density of 10 % . . . . 33
- 4.3 Precision, specificity and recall for density of 20 % . . . . 36

### 1 Description

In sections below, figures showing the performance, i.e. precision, specificity and recall are presented. Each figure corresponds to a figure containing the $F_1$-values in the main text. Each figure consists of matrix of 12 subfigures, where rows correspond to a one SNR-level (no noise, SNR 5, SNR 3 and SNR 1) and each column represents one sample size (1,000, 5,000 and 10,000 samples).

### 2 Performance of gPDC, PCMCI and mTE for 3-node chain-network

In this section each subfigure presents the variable of interest (coupling strength $W_p^{21}$, input mean value or noise power density) on the x-axis, the performance on the y-axis. The performance is measured with three metrics: precision (blue line), specificity (orange line) and recall (green line). The performance is presented for each method (gPDC, PCMCI and mTE) in its own figure.

#### 2.1 Precision, specificity and recall for varying coupling strengths

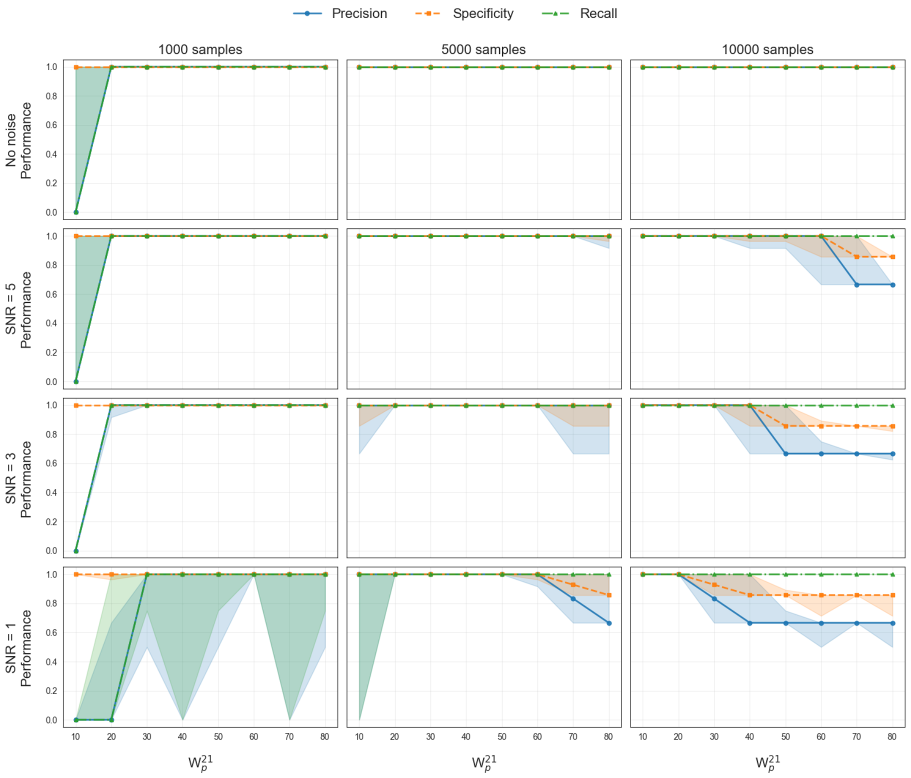


Figure 1: Precision, specificity and recall for coupling strength for gPDC.

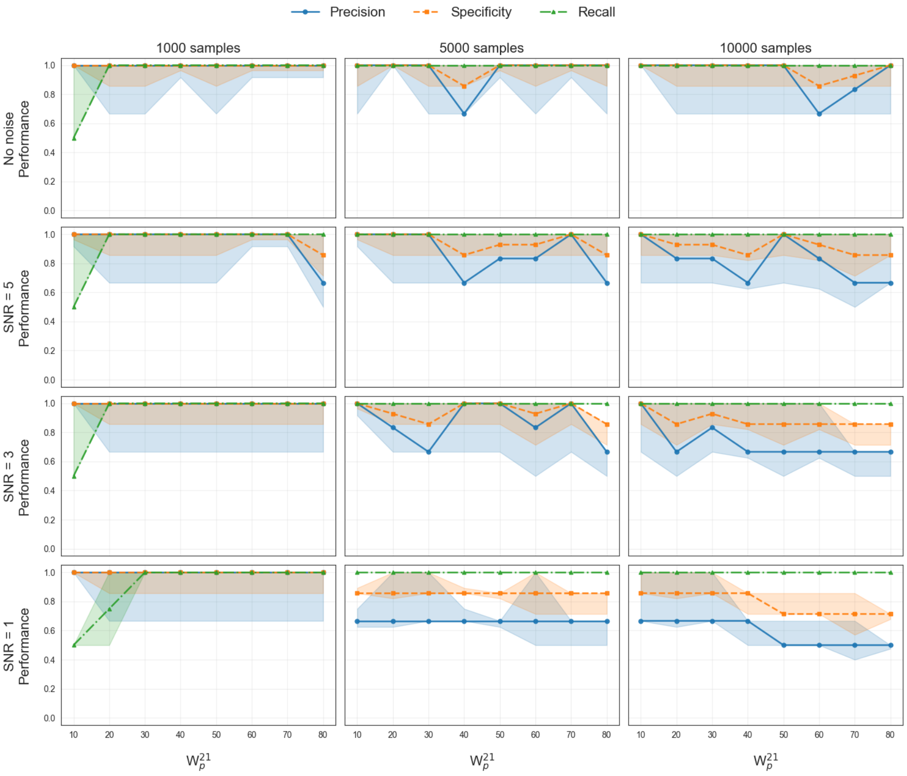


Figure 2: Precision, specificity and recall for coupling strength for PCMCI

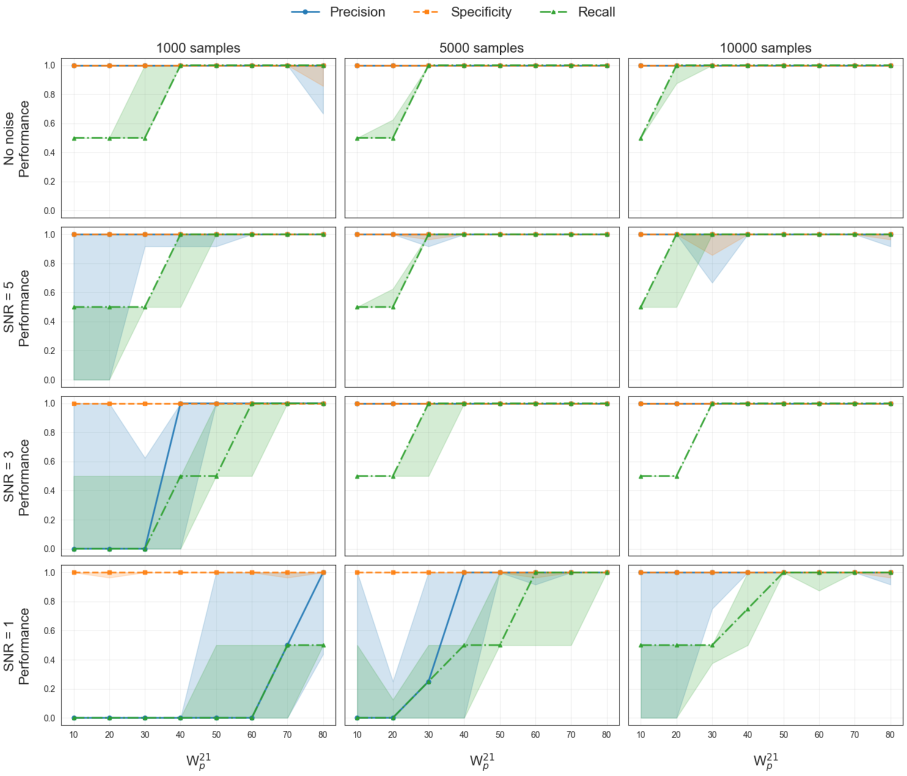


Figure 3: Precision, specificity and recall for coupling strength for mTE

#### 2.2 Precision, specificity and recall for varying mean input values

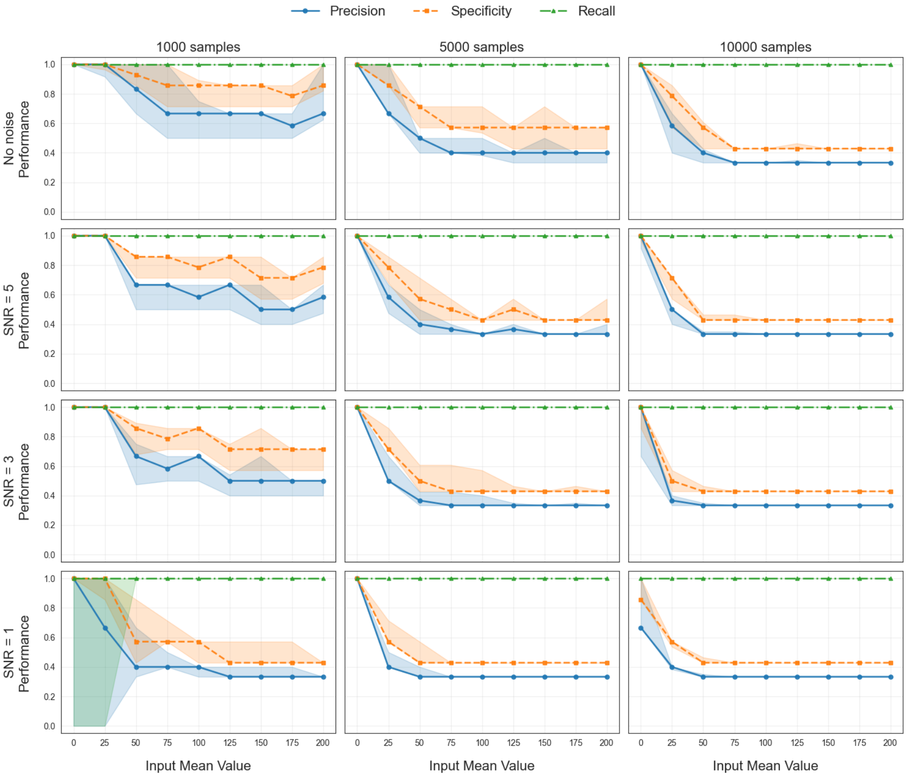


Figure 4: Precision, specificity and recall for mean input value for gPDC

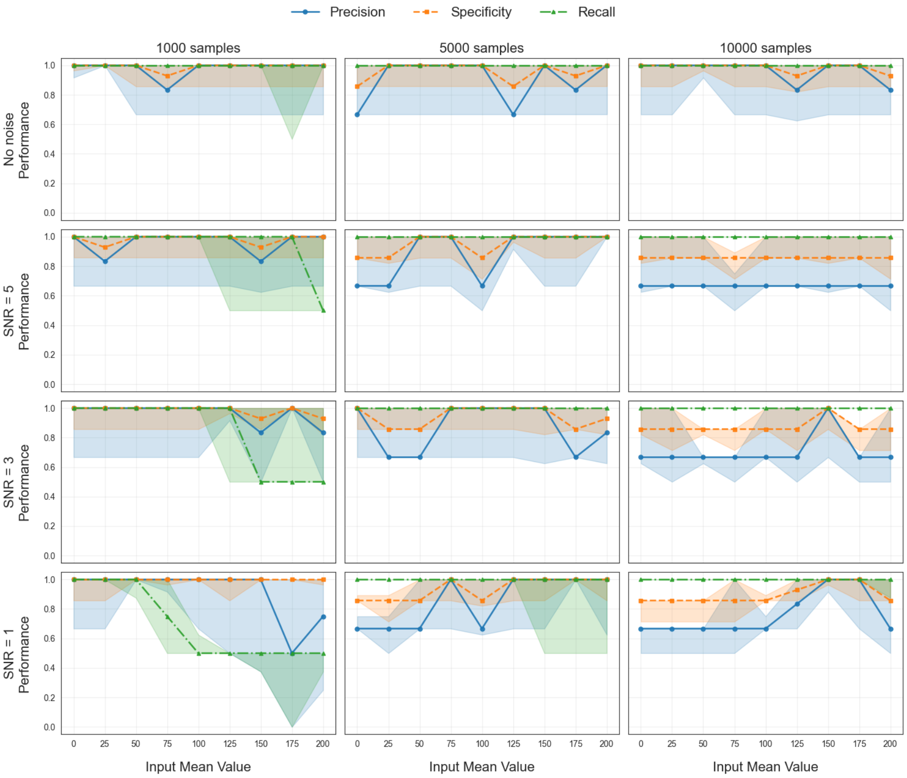


Figure 5: Precision, specificity and recall for mean input value for PCMCI

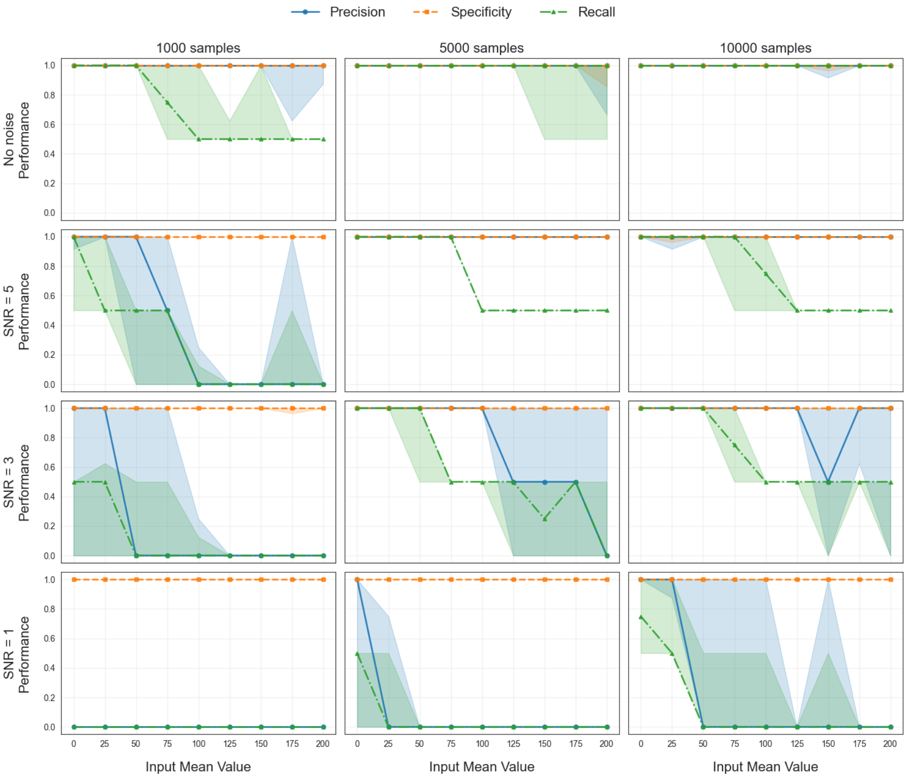



Figure 6: Precision, specificity and recall for mean input value for mTE

#### 2.3 Precision, specificity and recall for varying noise power densities

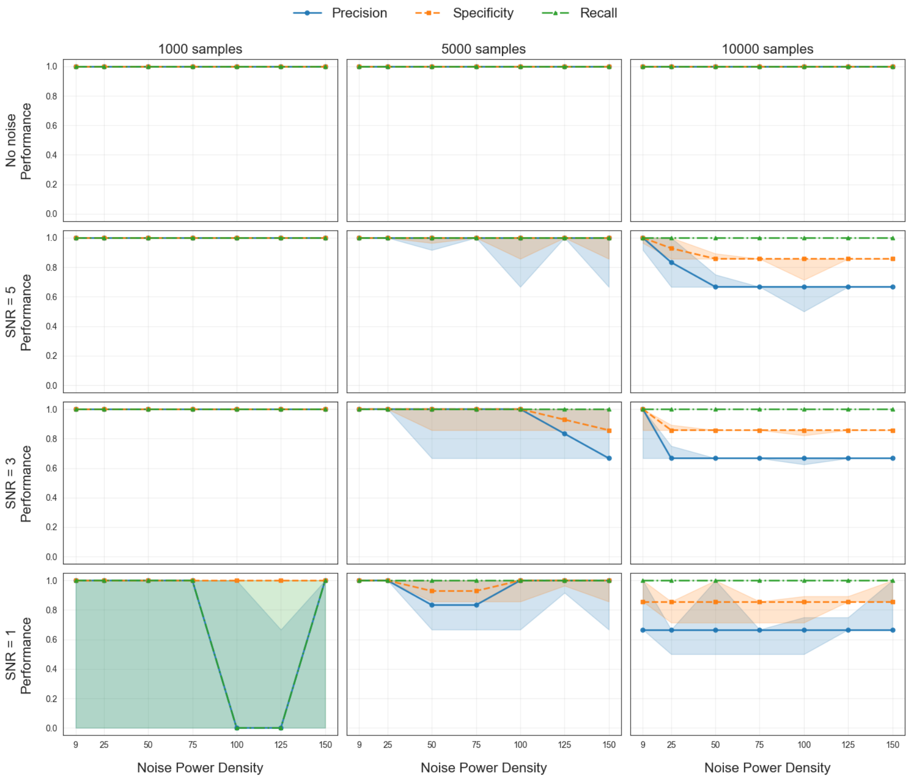


Figure 7: Precision, specificity and recall for noise power density for gPDC

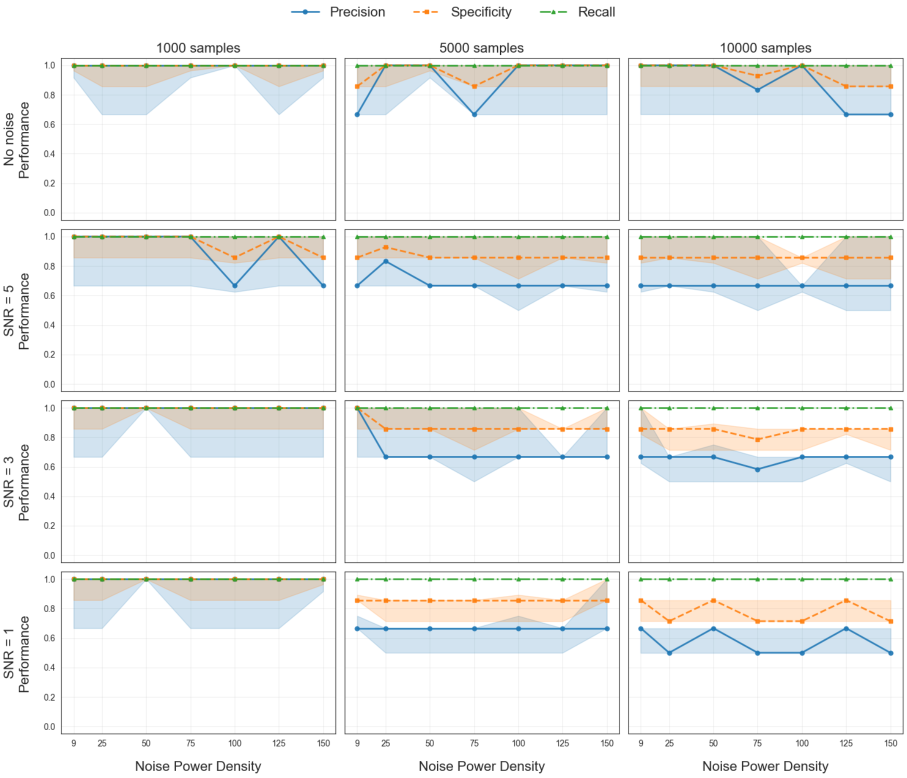


Figure 8: Precision, specificity and recall for noise power density for PCMCI

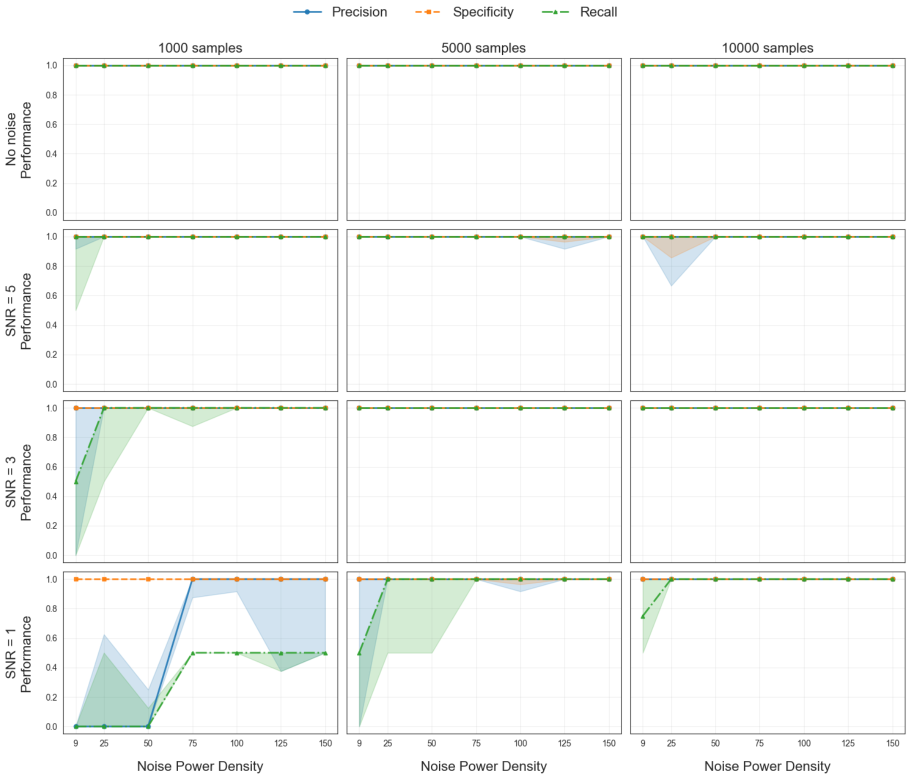


Figure 9: Precision, specificity and recall for noise power density for mTE

### 3 Performance of gPDC, PCMCI and mTE for NMM-simulations

In this section, each subfigure presents the three methods (gPDC, PCMCI, mTE) on the x-axis and the performance on the y-axis. Each performance metric (precision, specificity and recall) has its own figure. The colors in each subfigure denote a size of the network (20 (green), 40 (blue) and 60 (orange)). The subsections present the performance for each network density.

#### 3.1 Precision, specificity and recall for coupling strength 25-45

##### 3.1.1 Density of 5 %

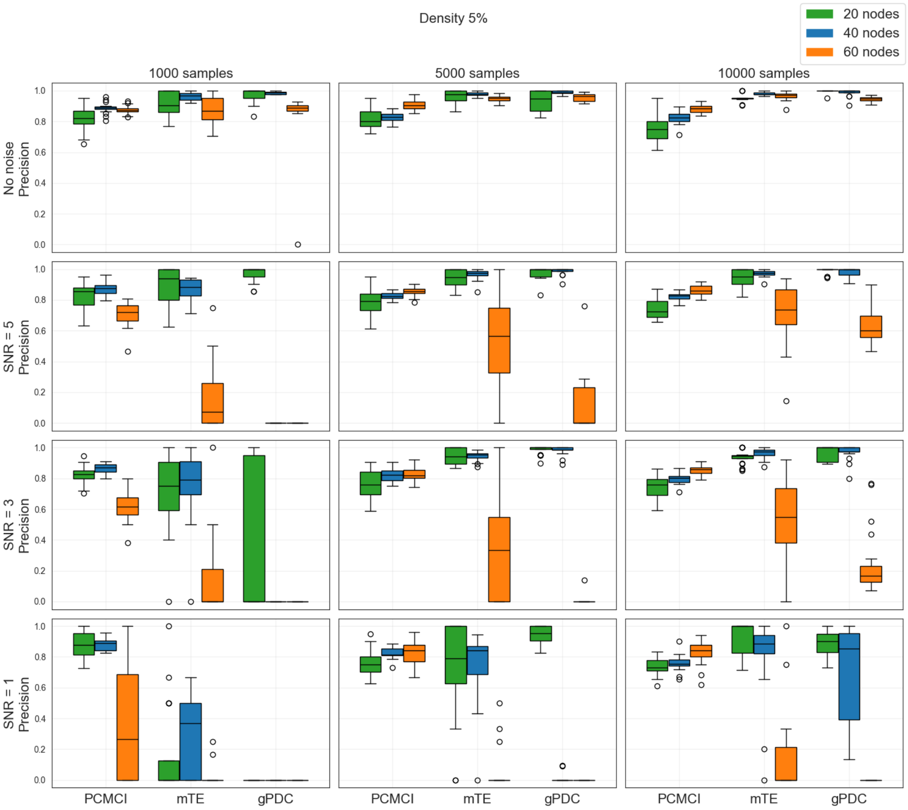



Figure 10: Precision for NMM-simulation results at 5 % connection density for coupling strength 25-45.

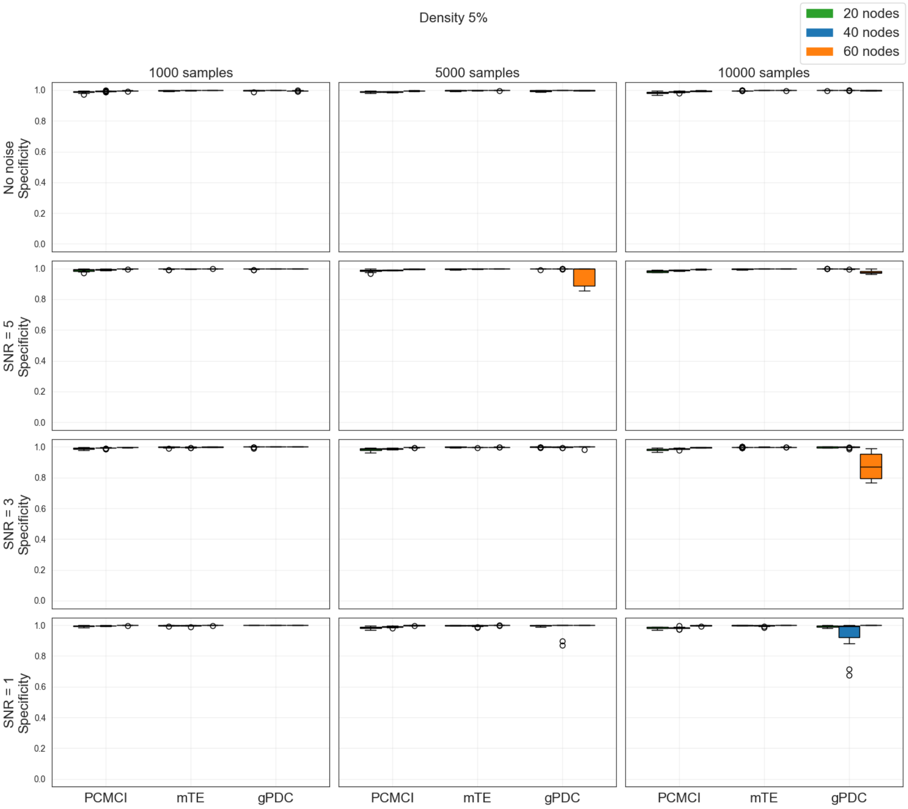



Figure 11: Specificity for NMM-simulation results at 5 % connection density for coupling strength 25-45.

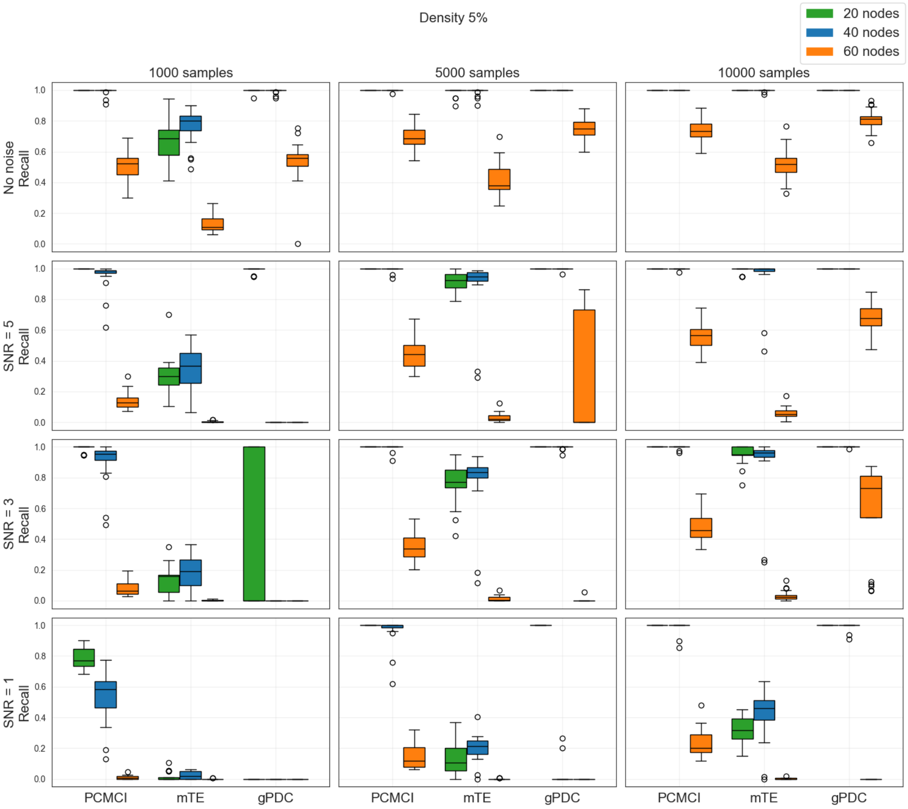


Figure 12: Recall for NMM-simulation results at 5 % connection density for coupling strength 25-45.

##### 3.1.2 Density of 10 %

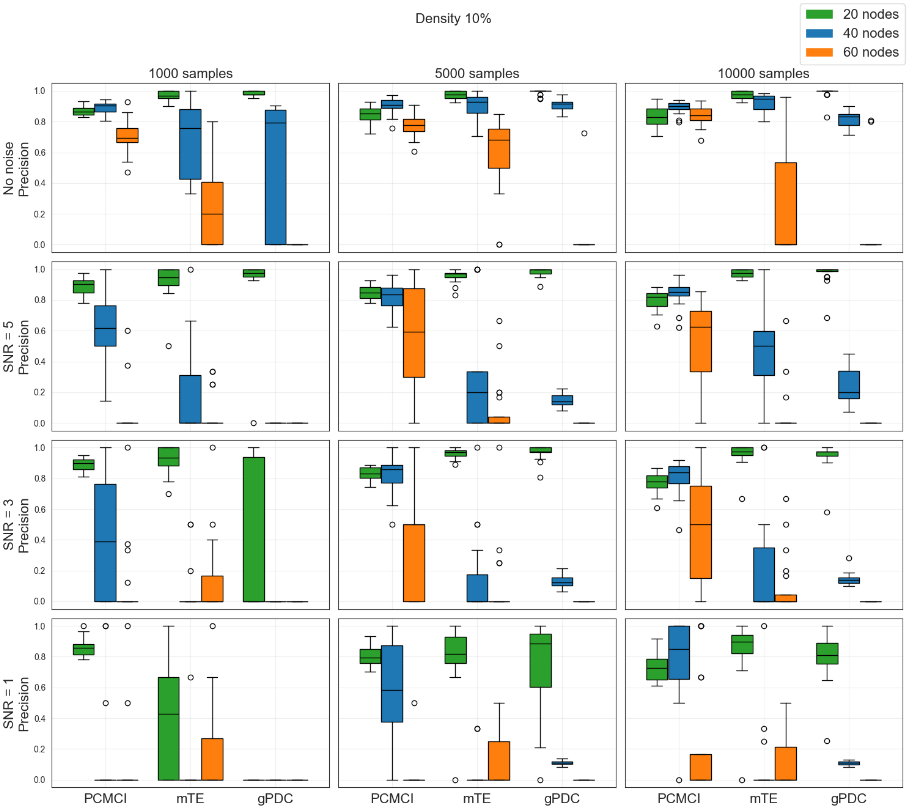


Figure 13: Precision for NMM-simulation results at 10 % connection density for coupling strength 25-45.

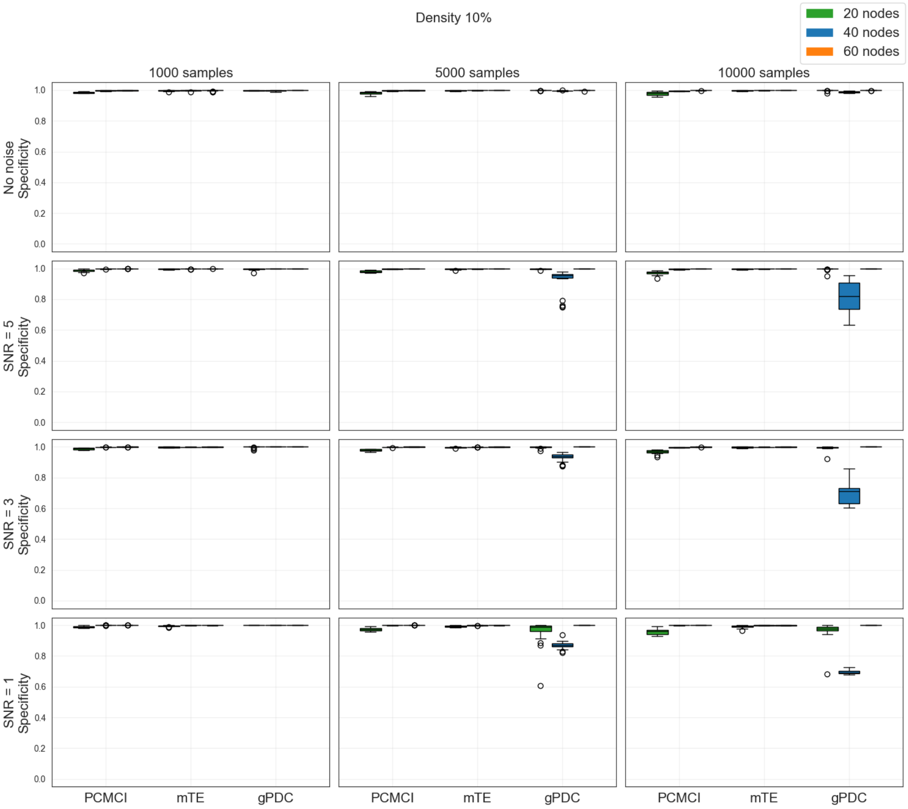



Figure 14: Specificity for NMM-simulation results at 10 % connection density for coupling strength 25-45.

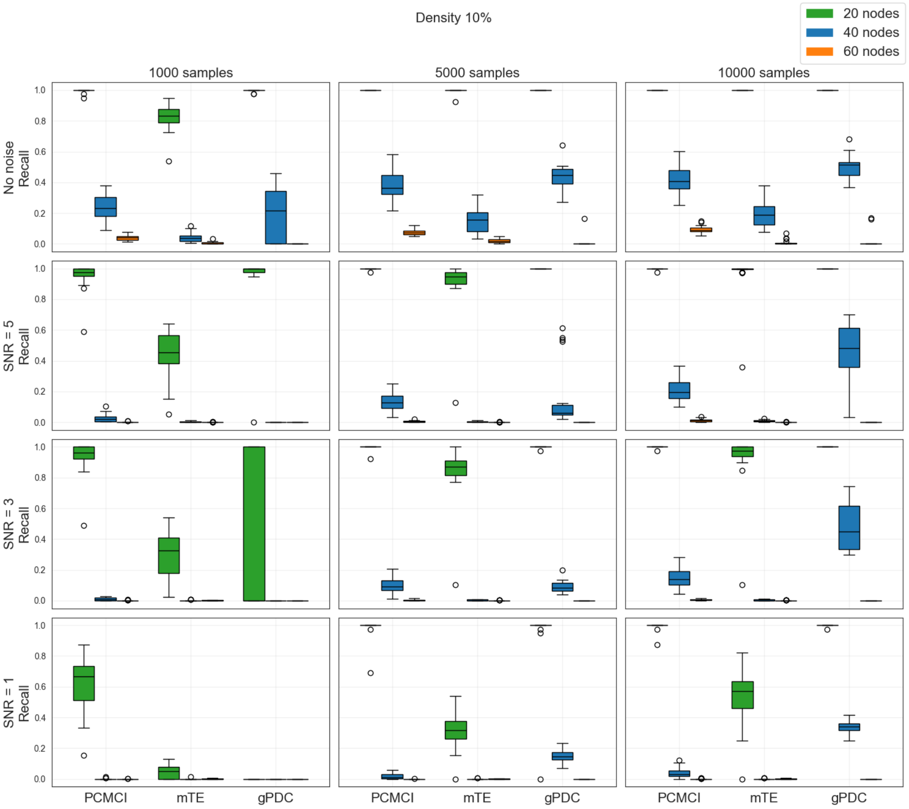


Figure 15: Recall for NMM-simulation results at 10 % connection density for coupling strength 25-45.

##### 3.1.3 Density of 20 %

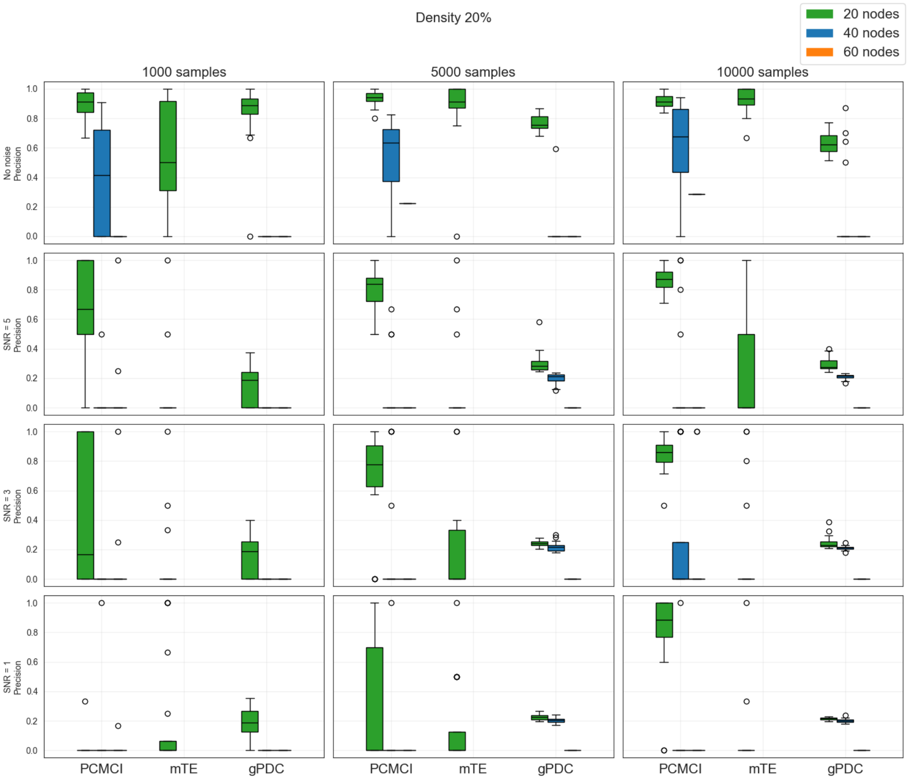


Figure 16: Precision for NMM-simulation results at 20 % connection density for coupling strength 25-45.

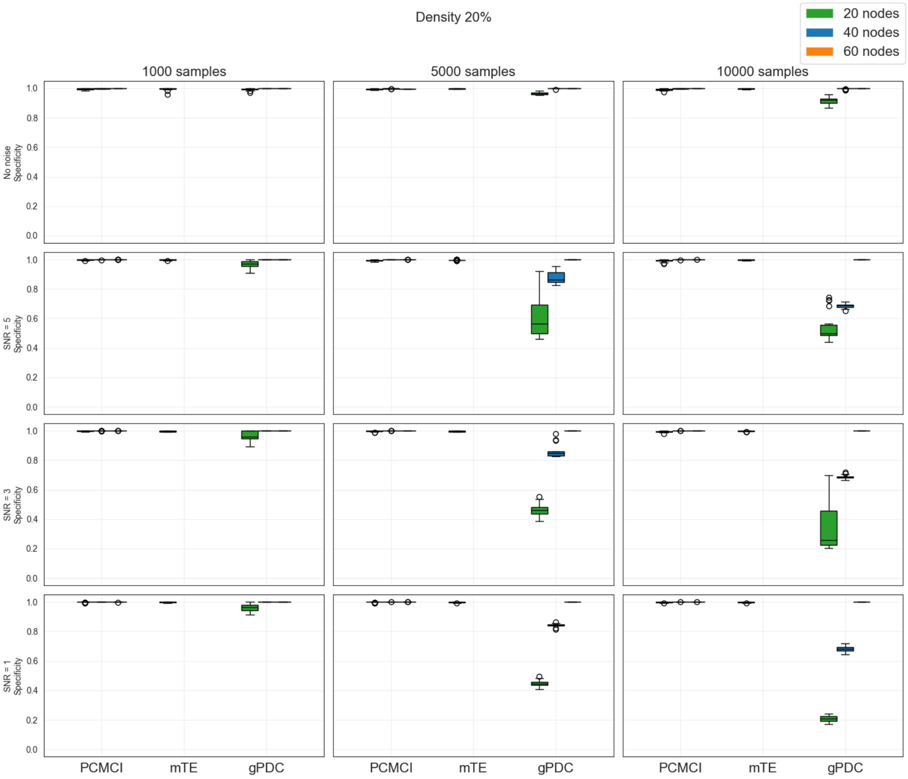


Figure 17: Specificity for NMM-simulation results at 20 % connection density for coupling strength 25-45.

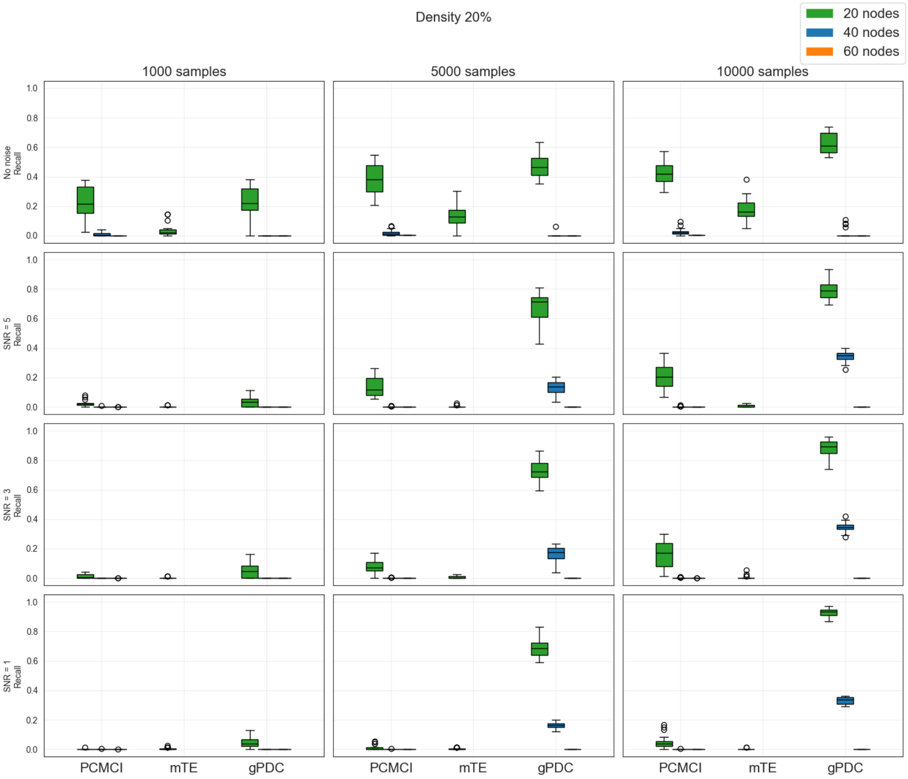


Figure 18: Recall for NMM-simulation results at 20 % connection density for coupling strength 25-45.

#### 3.2 Precision, specificity and recall for coupling strength 55-70

In this section, each subfigure presents the three methods (gPDC, PCMCI, mTE) on the x-axis and the performance on the y-axis. Each performance metric (precision, specificity and recall) has its own figure. The colors in each subfigure denote a size of the network (20 (green), 40 (blue) and 60 (orange)). The subsections present the performance for each network density.

##### 3.2.1 Density of 5 %

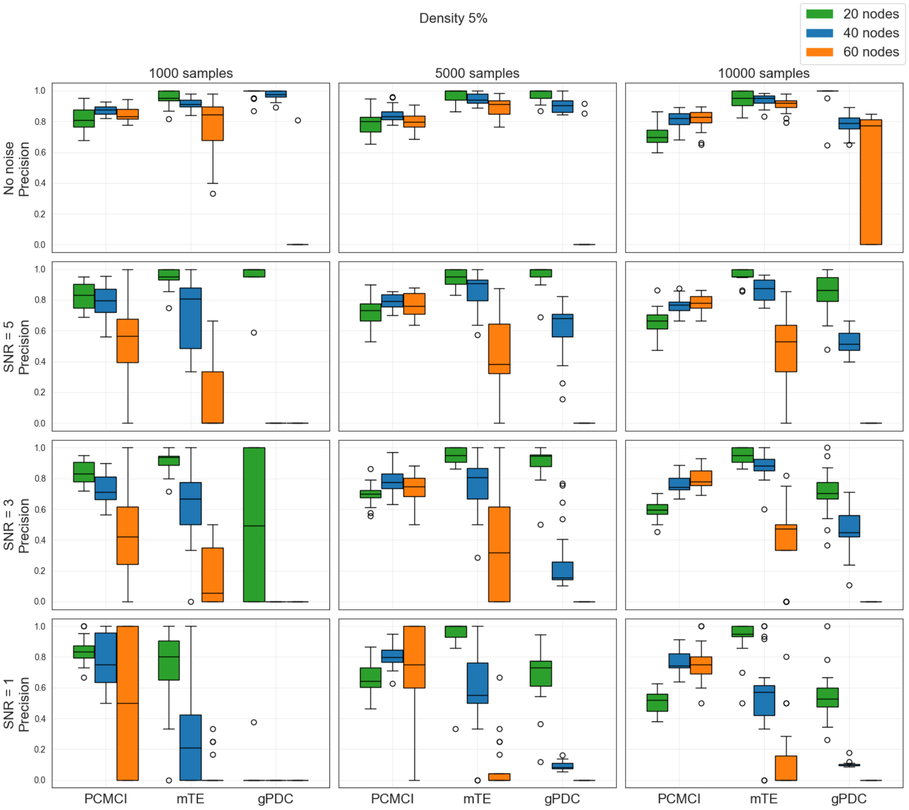


Figure 19: Precision for NMM-simulation results at 5 % connection density for coupling strength 55-70.

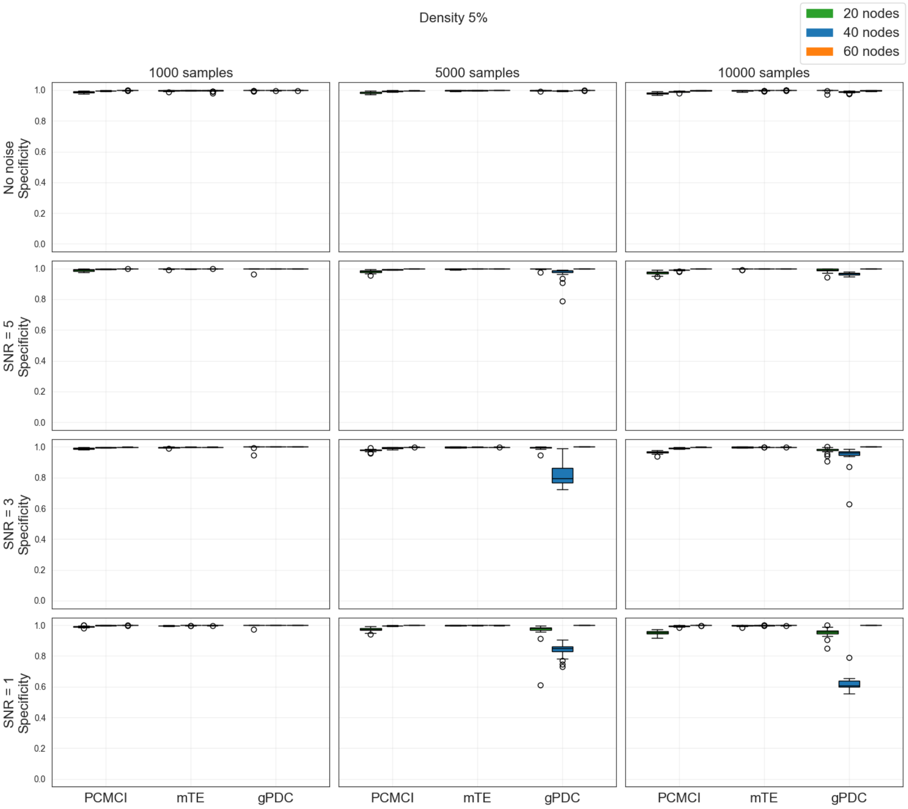



Figure 20: Specificity for NMM-simulation results at 5 % connection density for coupling strength 55-70.

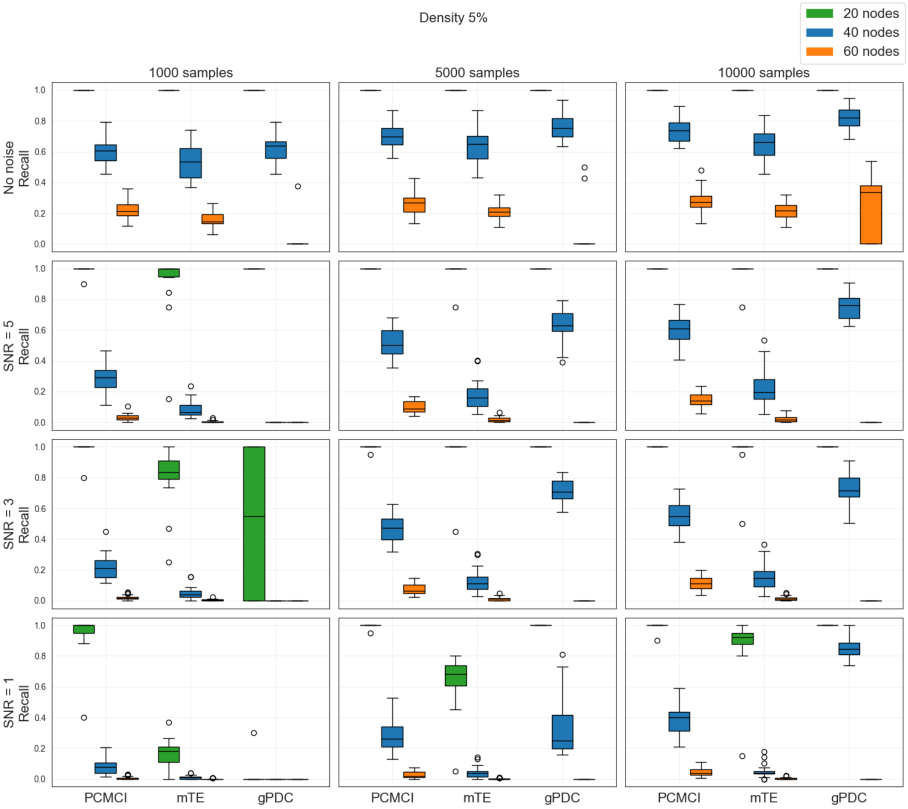


Figure 21: Recall for NMM-simulation results at 5 % connection density for coupling strength 55-70.

##### 3.2.2 Density of 10 %

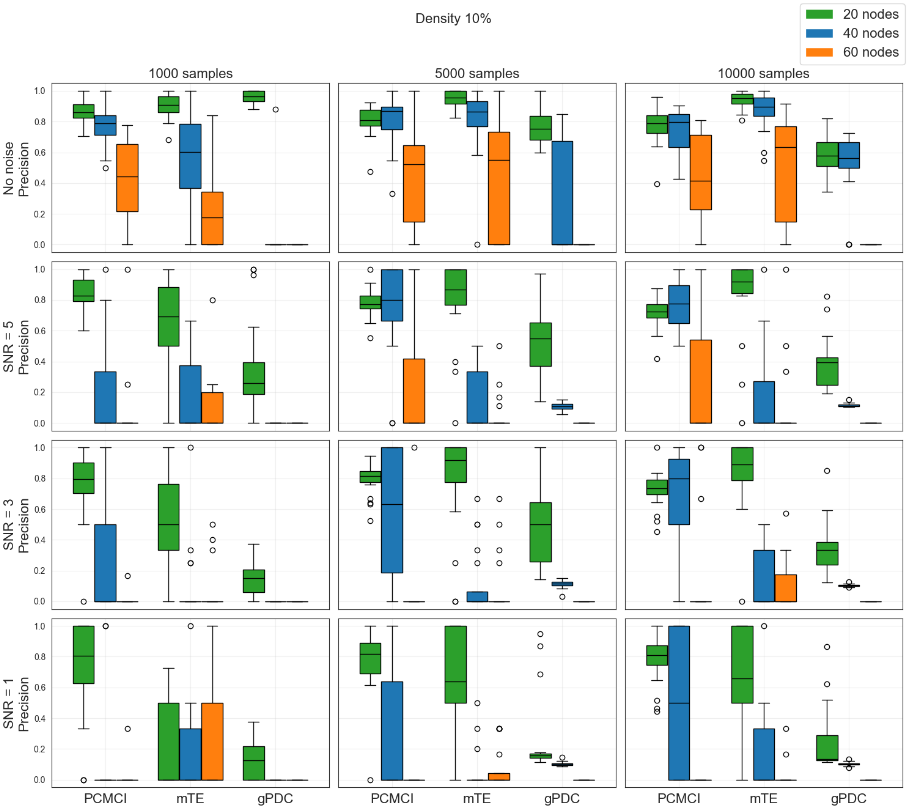


Figure 22: Precision for NMM-simulation results at 10 % connection density for coupling strength 55-70.

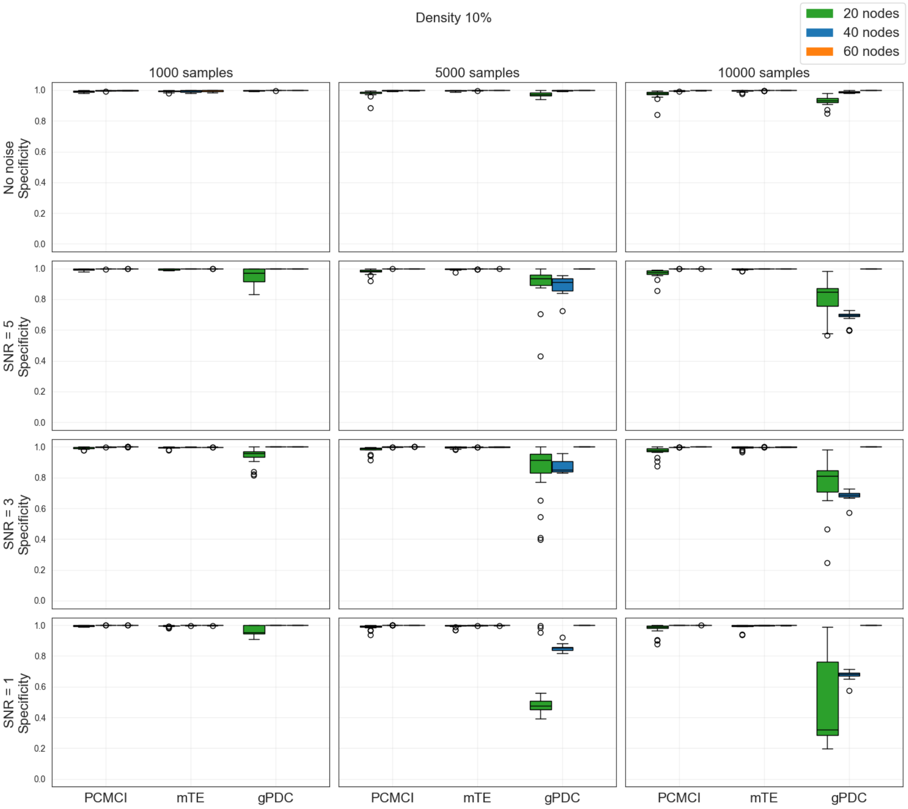


Figure 23: Specificity for NMM-simulation results at 10 % connection density for coupling strength 55-70.

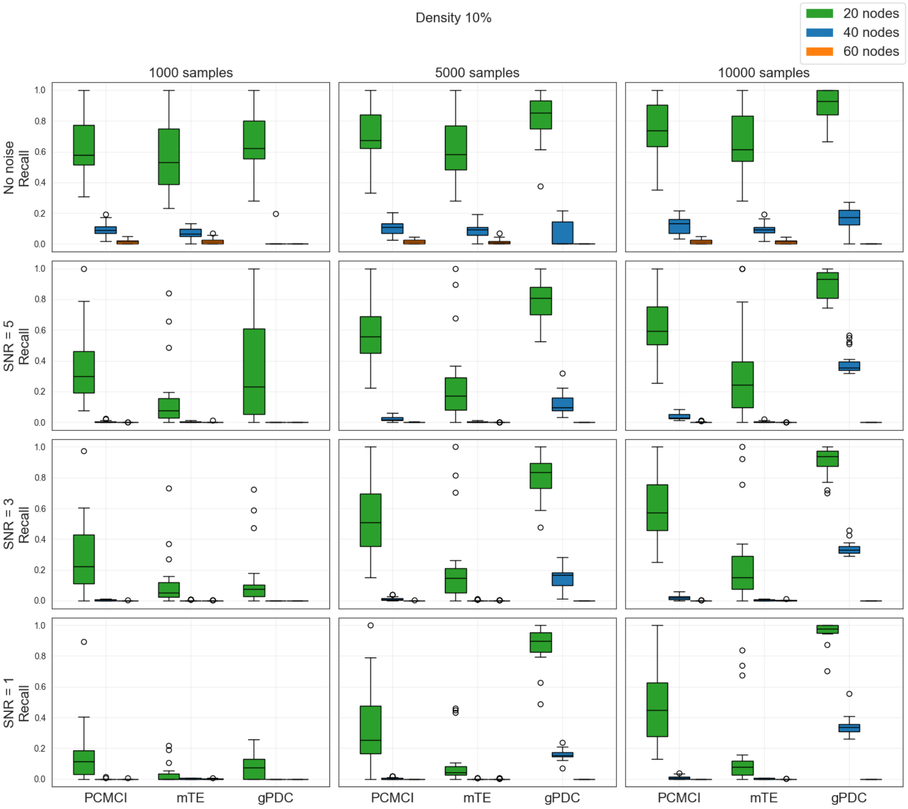


Figure 24: Recall for NMM-simulation results at 10 % connection density for coupling strength 55-70.

##### 3.2.3 Density of 20 %

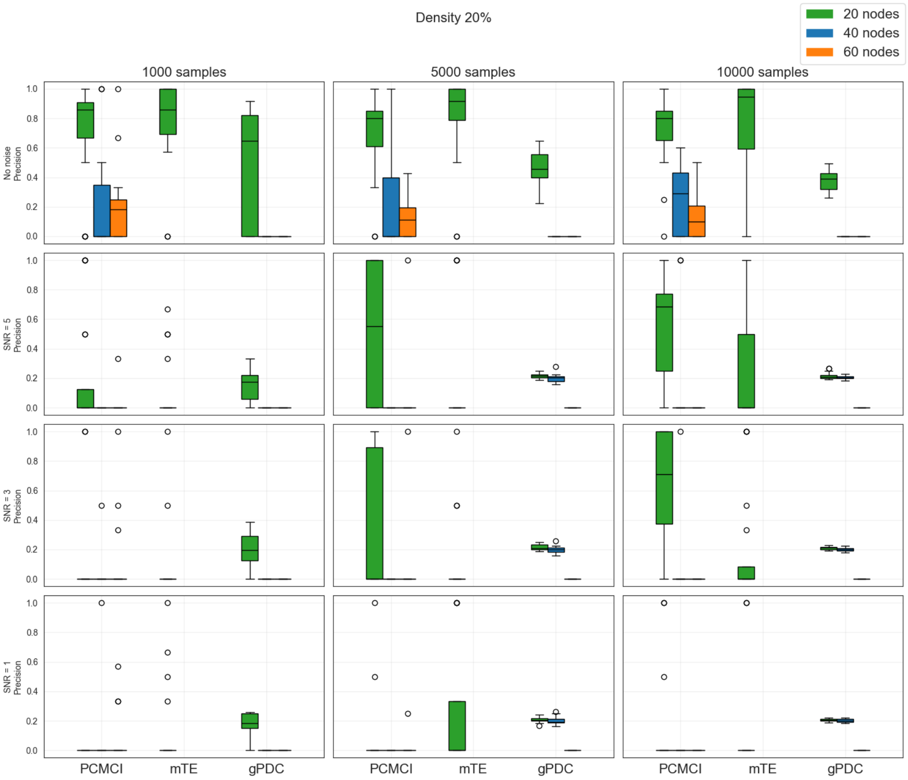



Figure 25: Precision for NMM-simulation results at 20 % connection density for coupling strength 55-70.

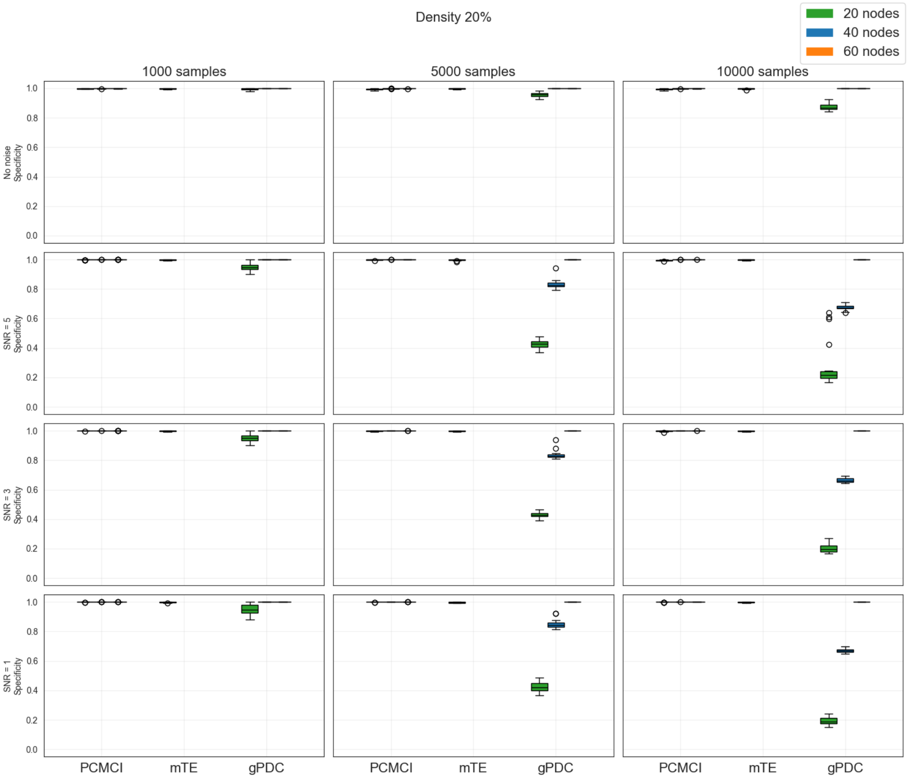


Figure 26: Specificity for NMM-simulation results at 20 % connection density for coupling strength 55-70.

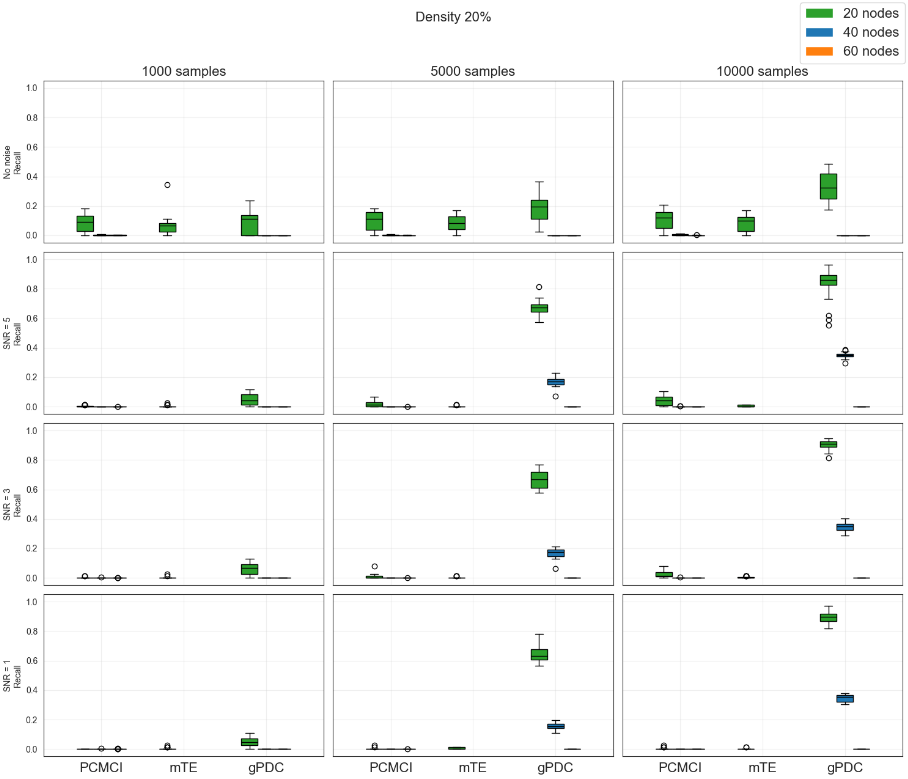


Figure 27: Recall for NMM-simulation results at 20 % connection density for coupling strength 55-70.

### 4 Performance of gPDC, PCMCI and mTE for MVAR-simulations

In this section, each subfigure presents the three methods (gPDC, PCMCI, mTE) on the x-axis and the performance on the y-axis. Each performance metric (precision, specificity and recall) has its own figure. The colors in each subfigure denote a size of the network (20 (green), 40 (blue) and 60 (orange)). The subsections present the performance for each network density.

#### 4.1 Precision, specificity and recall for density of 5 %

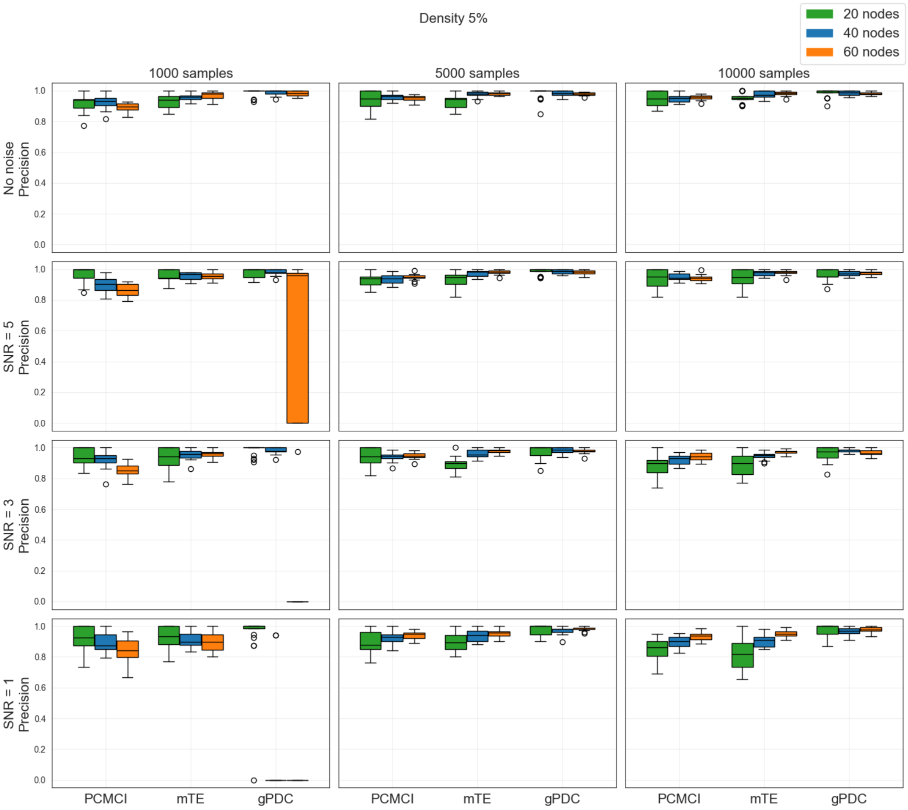



Figure 28: Precision for MVAR-simulation results at 5 % connection density.

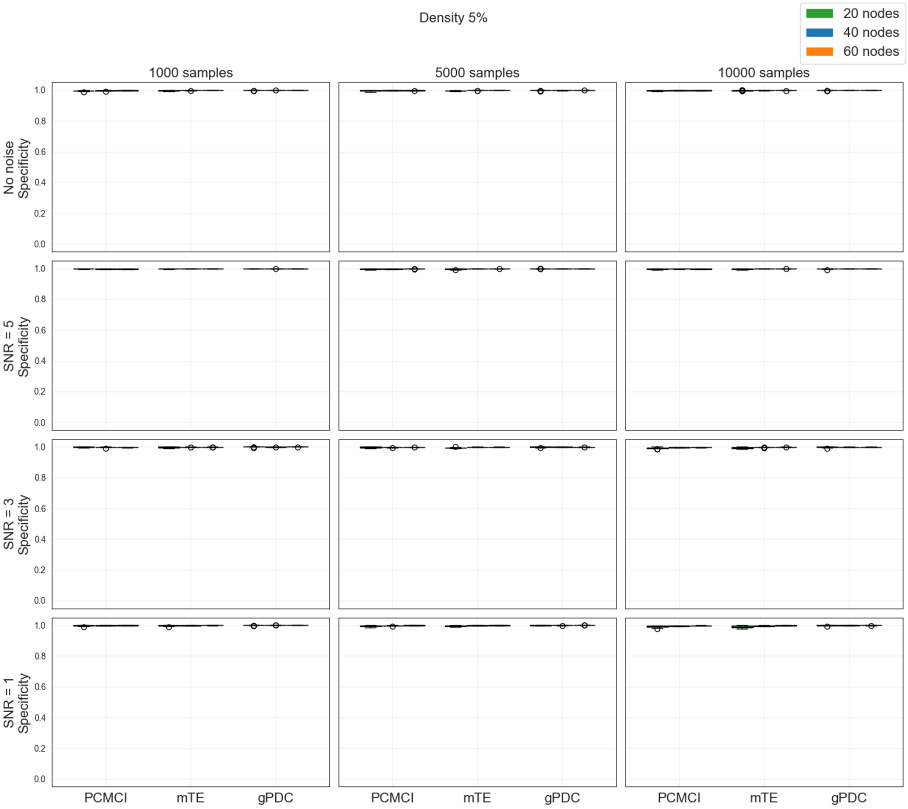


Figure 29: Specificity for MVAR-simulation results at 5 % connection density.

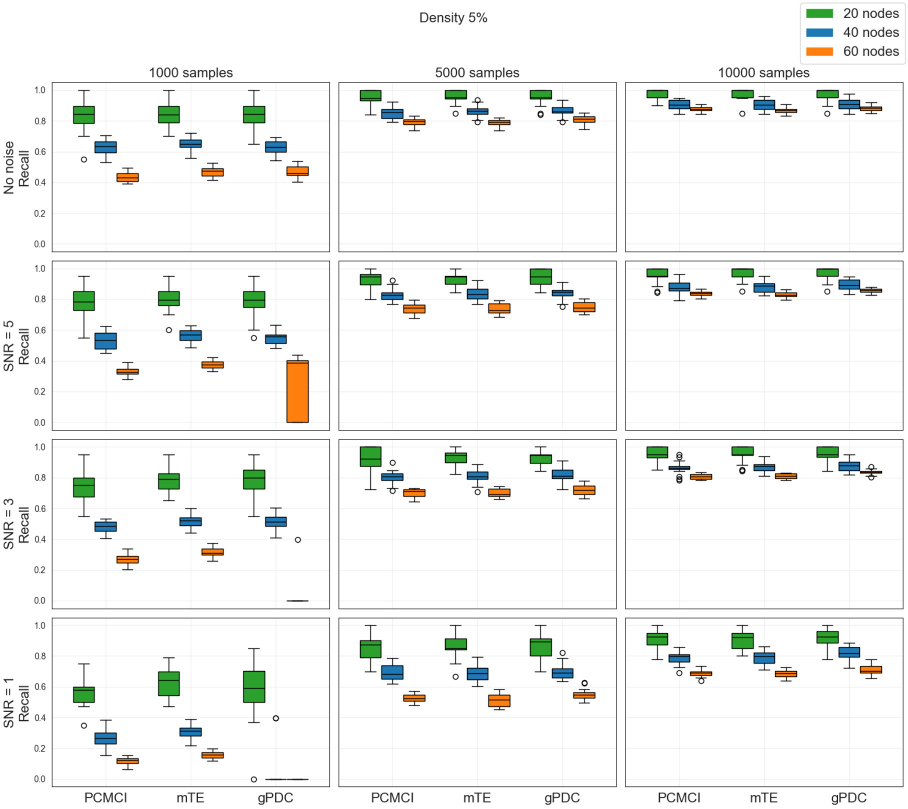



Figure 30: Recall for MVAR-simulation results at 5 % connection density.

#### 4.2 Precision, specificity and recall for density of 10 %

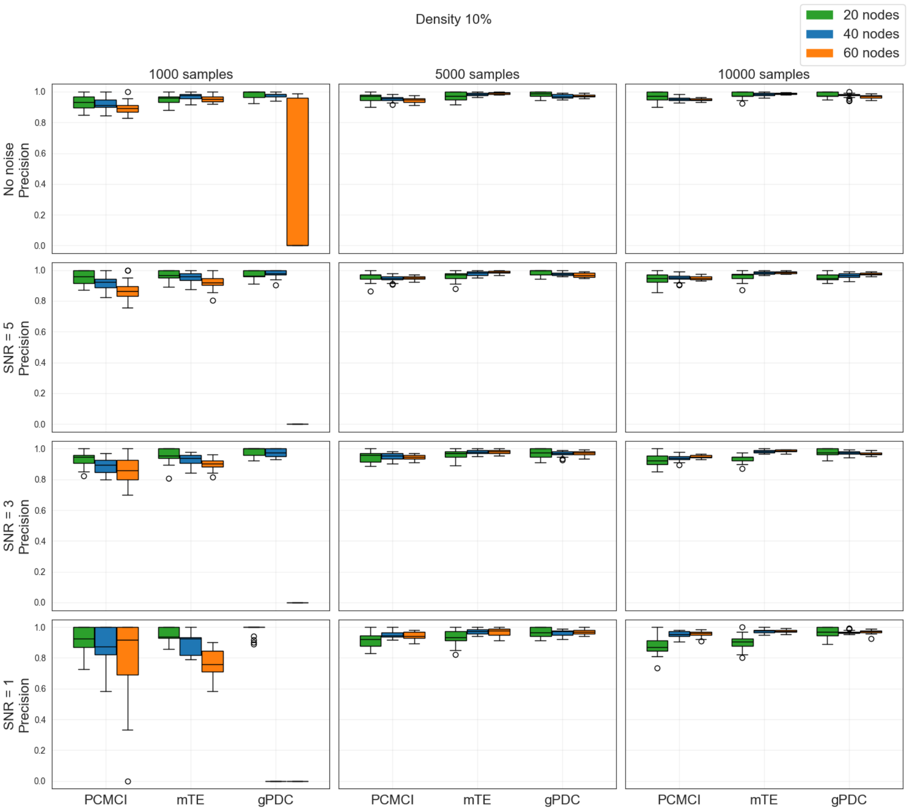


Figure 31: Precision for MVAR-simulation results at 10 % connection density.

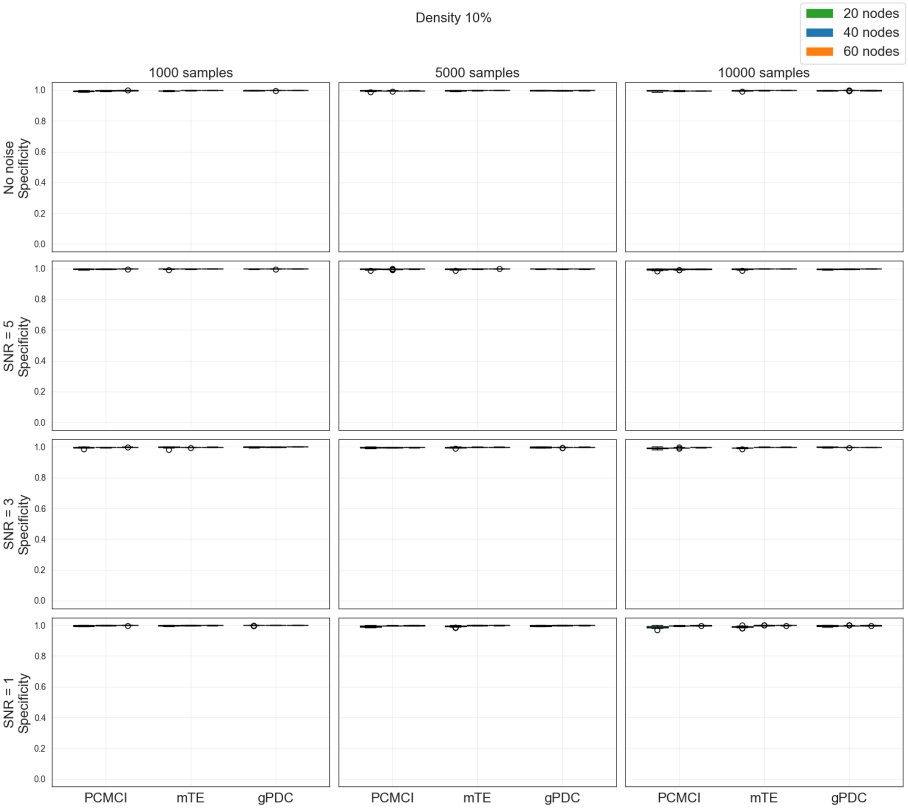


Figure 32: Specificity for MVAR-simulation results at 10 % connection density.

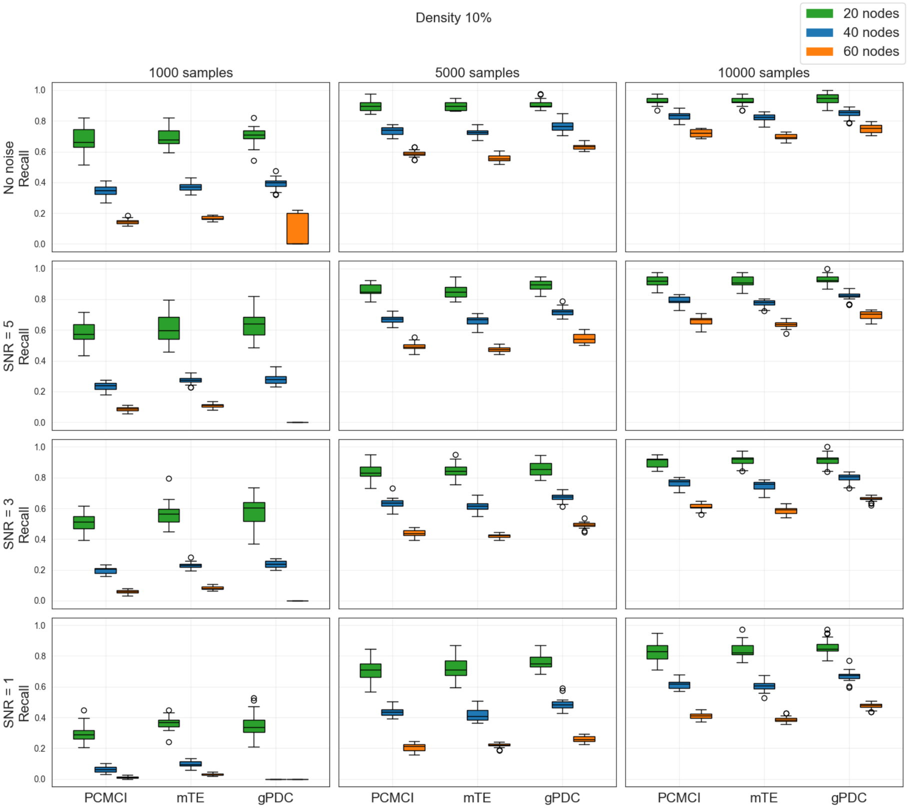


Figure 33: Recall for MVAR-simulation results at 10 % connection density.

#### 4.3 Precision, specificity and recall for density of 20 %

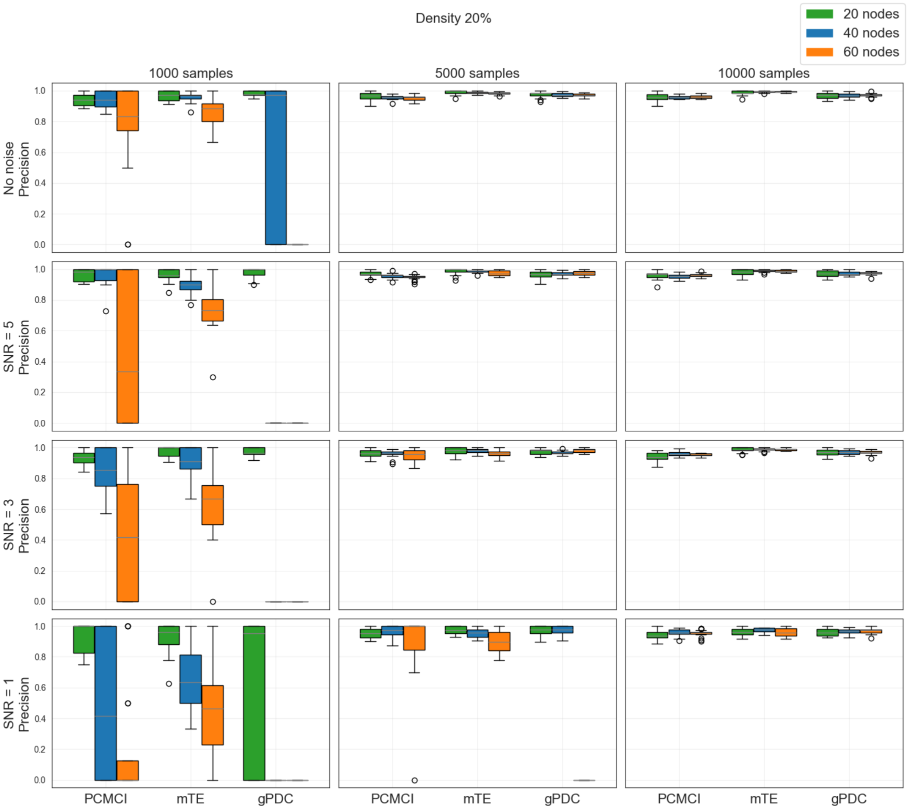


Figure 34: Precision for MVAR-simulation results at 20 % connection density.

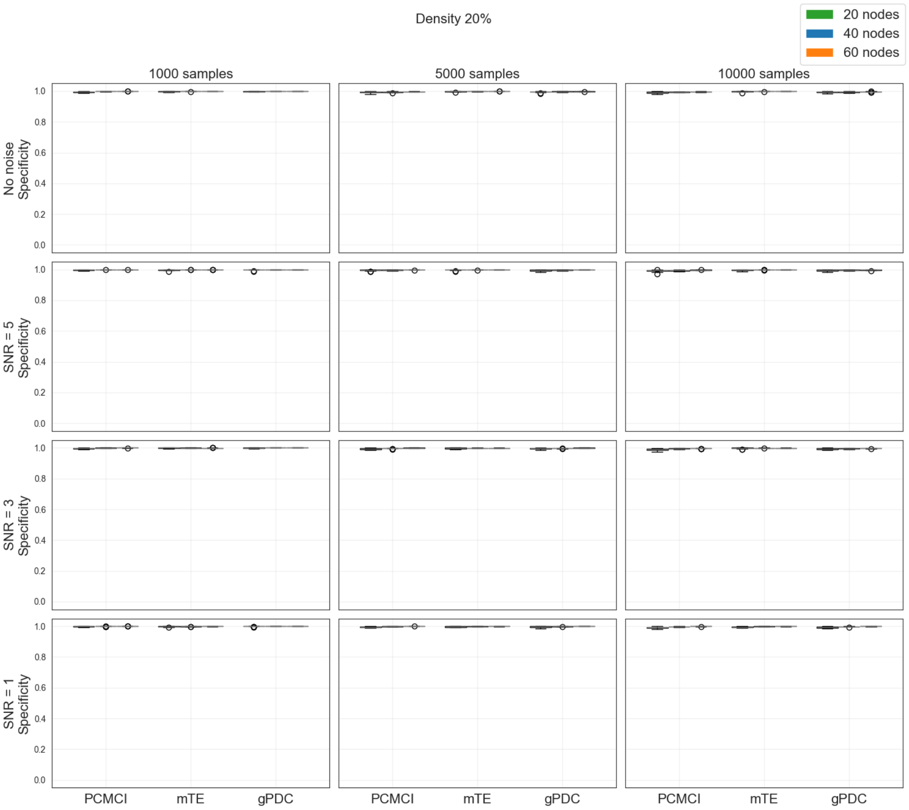


Figure 35: Specificity for MVAR-simulation results at 20 % connection density.

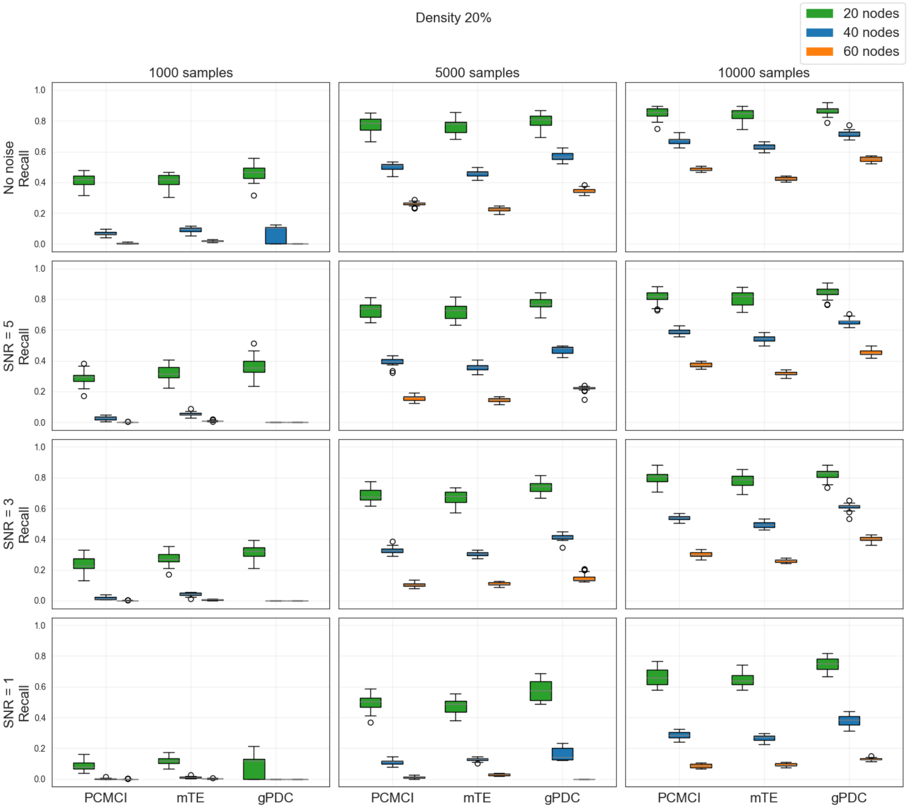



Figure 36: Recall for MVAR-simulation results at 20 % connection density.
